# Linking connectome structure to transient brain dynamics

**DOI:** 10.64898/2026.12.16.774499

**Authors:** Lluís Torres-Hugas, Luiz Pessoa, Alex Arenas

**Affiliations:** Departament d’Enginyeria Informàtica i Matemàtiques, Universitat Rovira i Virgili, Tarragona 43007, Spain; Department of Psychology, University of Maryland, College Park, MD 20742, USA; Complexity Science Hub Vienna, Vienna 1030, Austria

**Keywords:** Magnetoencephalography, Structural Connectome, Network Dynamics, Graph Modes, Brain Networks

## Abstract

Event-locked magnetoencephalography (MEG) transients provide time-resolved trajectories of how brain activity unfolds around movement onset. We ask whether the structural connectome describes these responses better than spatially defined networks when all networks use the same dynamical model. Here we use an operator-based graph-mode formulation in which edge fluxes relax over a finite timescale, yielding a graph telegrapher equation for fitting event-locked response trajectories. Fitting movement-onset-locked MEG trajectories from the Human Connectome Project motor task, we find that the structural connectome provides better in-sample fits than geometry-based graph controls between 2 and 13 Hz at 100 parcels. Supporting analyses link this advantage to the model’s constraints on temporal evolution and suggest a contribution from overall network properties. The structural connectome thus better describes low-frequency movement-related trajectories, although finer parcellations can favour one of the geometric controls in some frequency bands.

## Introduction

Macroscopic brain recordings show that brief events, such as movement onset, sensory stimulation, or externally delivered perturbations, are often followed by structured, reproducible spatiotemporal transients^[1–4]^ (Fig. 1). A growing literature has characterized such transient responses in electrophysiological recordings^[4–6]^, including travelling-wave phenomena observed at mesoscopic and macroscopic scales^[7]^, and related them to large-scale network organization^[8,9]^. More broadly, an active line of work has framed structure-function relations in terms of network communication, that is, dynamical processes by which signals propagate along the connectome^[10–12]^. Recent intracranial-stimulation work shows that such models, based on diffusion-MRI estimates of structural connectivity, can describe how responses to focal stimulation spread across the cortex at millisecond timescales^[13]^, consistent with a role for anatomy and geometry in post-event redistribution^[8,14,15]^. Yet it remains unclear whether the structural connectome describes post-perturbation trajectories better than geometry-based graph operators within the same dynamical model. This question is sharpened by recent evidence that cortical geometry, represented through surface eigenmodes, can account parsimoniously for many functional patterns previously attributed to interregional connectivity^[14]^.

**Fig. 1.**
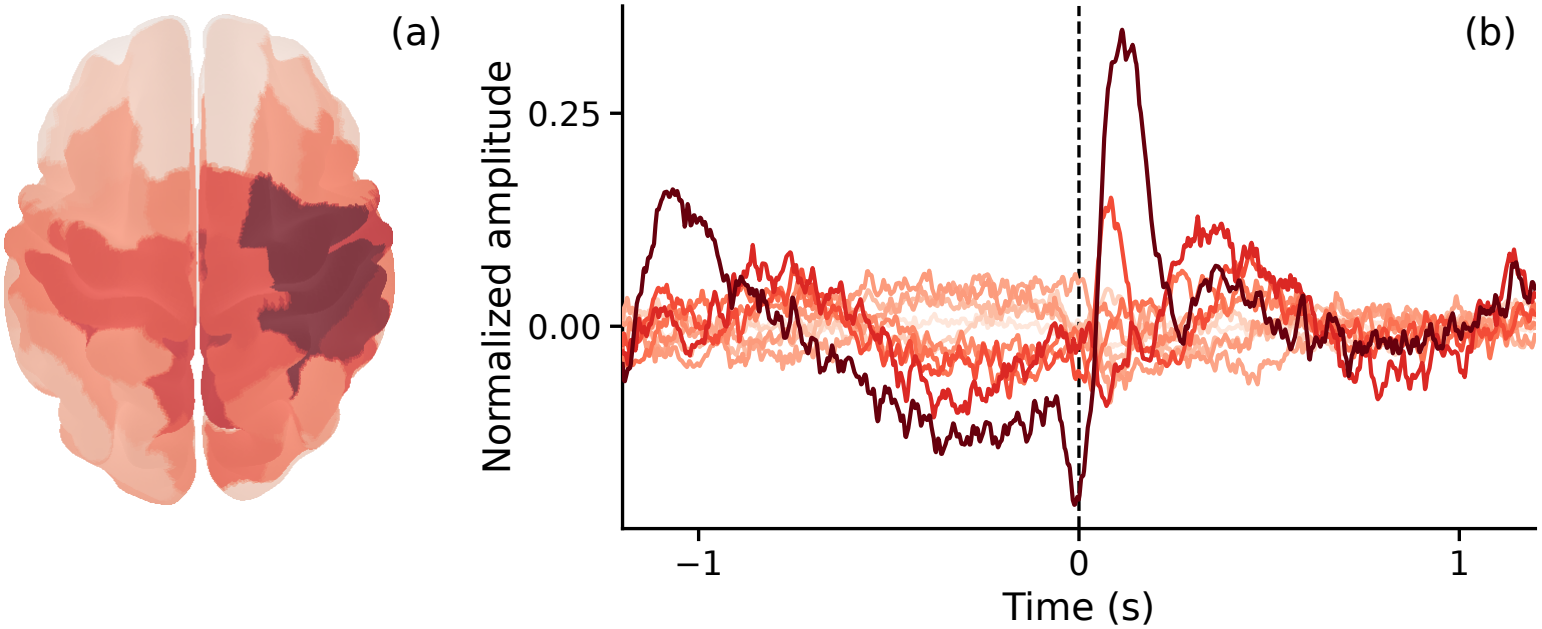
Cortical responses around left-hand movement. (a) Brain parcels coloured by their average signal magnitude during the first 500 ms after movement onset, across 51 participants. Darker red indicates larger signal magnitudes. (b) Average time courses from ten regions spanning the amplitudes shown in (a). Colors link the traces to the map, and the dashed line marks movement onset. The traces show trial-averaged responses averaged across participants, normalized by the maximum absolute group-averaged amplitude across all parcels and the full epoch.

Most structure-function studies address this question through static or time-aggregated observables. Functional connectivity has provided important links between anatomy and brain dynamics^[16–18]^, including evidence that functional network organization varies across frequency bands^[19]^, but it is typically defined through time-aggregated statistical dependence. This motivates a complementary approach using event-locked time series to examine how the transient response evolves. A further difficulty is that structural connectivity is strongly correlated with Euclidean distance, motivating comparison with graph controls based on spatial geometry^[8,14,15]^. For transient responses, models of how activity spreads between regions offer one way to explore this question.

To study how connectivity relates to these responses, a model can describe how activity flows between connected regions. When flow between connected regions responds instantly and proportionally to differences in activity, the result is a linear diffusion model^[20]^. Each graph mode with a positive eigenvalue then relaxes monotonically. Although mathematically convenient, this approximation motivates comparison with models in which transport has an intrinsic relaxation timescale, especially on metric or pathway-constrained networks^[21,22]^. In the brain, transmission is constrained by axonal conduction^[7,23,24]^, and continuum neural-field models on the cortical sheet capture this via wave equations with finite propagation speed^[25,26]^; in other distributed systems, such as power grids, signals also evolve through networked dynamical couplings^[27]^. This raises the question of how to represent transmission times in models of activity spreading between regions.

Finite transmission times are commonly represented through delays or temporal kernels in node-to-node interactions^[28,29]^. Here we take an alternative route: we use an edge-flux model in which each node-to-node interaction is itself instantaneous in form, but the flux along an edge relaxes toward the instantaneous gradient over a characteristic time *τ* . The distinction is analogous to that between the classical heat equation and the Maxwell-Cattaneo correction in continuum transport^[30–32]^, where finite propagation speed emerges by allowing flux to relax toward the gradient. On a finite graph, the same principle defines a model of transient relaxation, without assigning a strict propagation speed in physical space.

In the present paper, we use an operator-based framework that moves graph-mode analysis from spatial pattern comparison to trajectory-level fitting of transient brain responses. The resulting graph telegrapher equation^[21,33]^ defines a dynamical modal basis in which each network mode follows an analytically constrained time course. We apply this framework to movement-onset-locked MEG trajectories from the Human Connectome Project motor task and compare fits obtained on a group-averaged structural connectome^[34]^ with two geometry-based graph controls: an exponential distance rule network and a local geometric graph. We model activity averaged within cortical regions using a simple dynamical law. At this level, we ask how the overall organisation of anatomical connections compares with networks defined by spatial proximity. These controls describe geometry through graphs of interregional connections, whereas surface-eigenmode formulations describe the cortical sheet directly^[14]^. We chose the motor paradigm because EMG-based onset times provide a precise event marker for fitting trial-averaged transients. Responses from runs 10 and 11 are pooled within each participant and condition. At 100 parcels, we find that the structural connectome improves in-sample reconstructions between 2 and 13 Hz, especially between 4 and 9 Hz. Further comparisons examine which features of the responses and the model contribute to this difference.

## Results

### Flux-relaxation transport on networks

To formalize the idea that post-perturbation redistribution may reflect a finite relaxation time along pathways, we begin from the continuum distinction between classical diffusion and Maxwell-Cattaneo transport. Classical diffusion follows from the conservation law 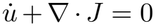 together with the instantaneous constitutive relation *J* = −*D*∇*u*. If the flux relaxes over a finite timescale, this relation is replaced by the Maxwell-Cattaneo law^[32]^

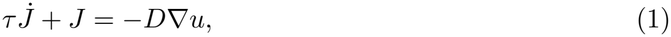

which, together with the conservation law, eliminates *J* and gives the telegrapher equation

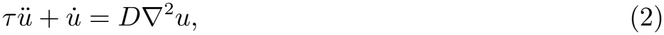

a damped wave equation with finite propagation speed 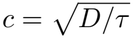 in the continuum setting^[30,33]^. The relaxation timescale is thus placed in the transport pathways, namely the flux, rather than in the conserved field itself. On the finite graph considered below, we use the same constitutive principle to obtain hyperbolic modal relaxation, without interpreting the combinatorial model as a strict metric propagation law.

To discretize this principle on a network *G* = (*V, E*), we separate conservation from the constitutive choice using discrete operators^[35,36]^. Let *x* ∈ ℝ^|*V* |^ be an effective node activity variable treated, at the level of the model, as a redistributed quantity, and let *J* ∈ ℝ^|*E*|^ be the oriented edge flux. With the oriented incidence matrix **B**_1_ ∈ ℝ^|*V* |×|*E*|^, the discrete divergence is div = −**B**_1_ and the discrete gradient is grad 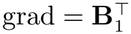. Conservation reads

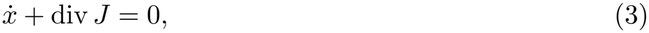

which imposes conservation of total latent node activity. Flux relaxation is then encoded by a discrete Maxwell-Cattaneo law on edges,

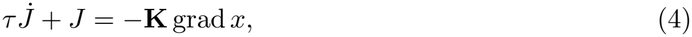

where **K** is the diagonal matrix of nonnegative edge weights; **K** = **I** gives the unweighted case. Eliminating *J* by differentiating (3) and using (4) gives

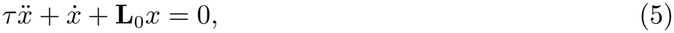

where 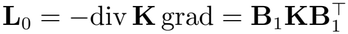 is the weighted combinatorial graph Laplacian^[20]^. Equation (5) is the network analogue of (2): a hyperbolic relaxation law in which the onset of underdamped behavior is controlled by the Laplacian spectrum of the underlying network. We use this linear graph-transport family as an effective description of cortical responses over a fitting window that may include ongoing neural input.

### Spectral thresholds for underdamped modes

The dynamics in Eq. (5) are diagonal in the eigenbasis of the Laplacian. For a connected graph, let {*v*_*k*_} be an orthonormal set of eigenvectors of **L**_0_ with eigenvalues 0 = *λ*_1_ *< λ*_2_ *≤* · · · *≤ λ*_|*V* |_. Writing *x*(*t*) =∑_*k*_ *z*_*k*_(*t*)*v*_*k*_ and using **L**_0_*v*_*k*_ = *λ*_*k*_*v*_*k*_, each modal amplitude follows

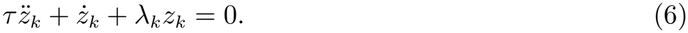

Substituting *z*_*k*_(*t*) ∝ *e*^*rt*^ gives the characteristic equation *τr*^2^ + *r* + *λ*_*k*_ = 0, with roots

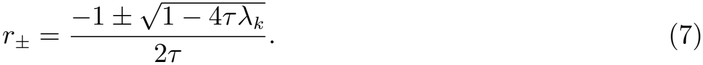

Thus mode *k* is overdamped when 4*τλ*_*k*_ *<* 1, and becomes underdamped when

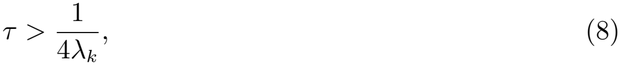

with oscillation frequency

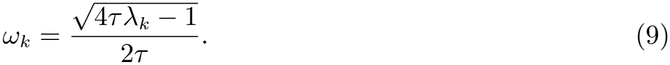

Since *λ*_1_ = 0 corresponds to the uniform eigenvector, oscillatory modes can only occur for *k ≥* 2. As *τ* increases, modes become underdamped in descending order of their eigenvalues. The first transition occurs at *τ* = (4*λ*_|*V* |_)^−1^. The algebraic connectivity^[37]^ determines the last,

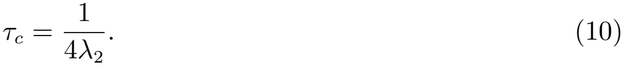

Above this threshold, the slowest nonuniform mode and all other nonconstant modes have an underdamped solution. Below it, overdamped and underdamped modes may coexist, depending on the rest of the spectrum. Figure 2 illustrates these regimes.

**Fig. 2.**
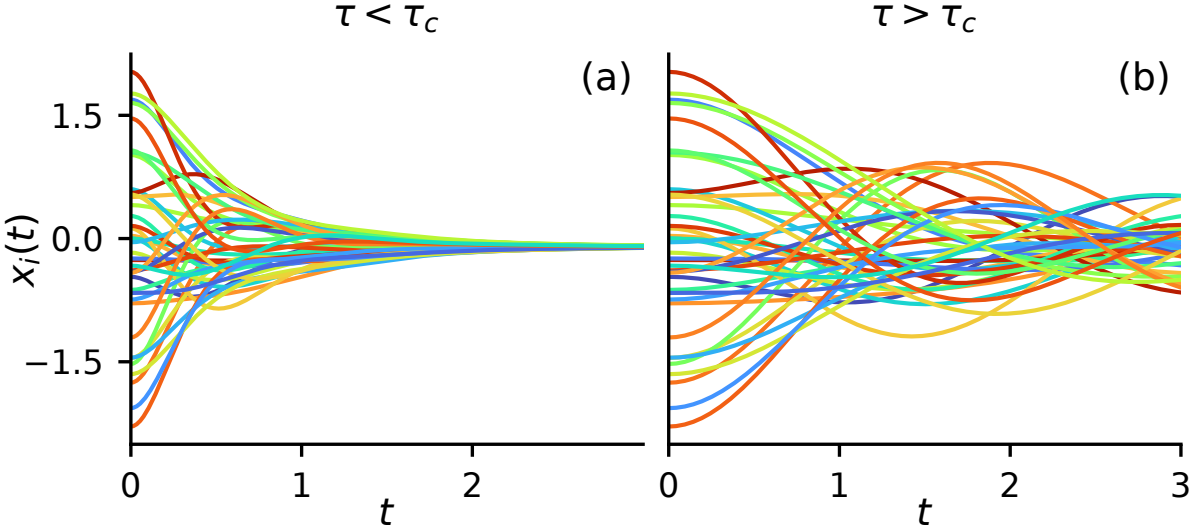
Network relaxation around the slowest-mode threshold. (a) At *τ* = *τ*_*c*_*/*3, the slowest nonconstant mode is overdamped. Modes with larger eigenvalues may oscillate. (b) At *τ* = 3*τ*_*c*_, all nonconstant modes are underdamped. Here *τ*_*c*_ = (4*λ*_2_)^−1^, with *λ*_2_ the Laplacian spectral gap. Colors identify the same nodes in both panels. Simulations use a random *k*-regular graph (*N* = 40, *k* = 4) with *x*(0) ∼ *N* (0, 1) and 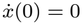.

### The structural connectome improves reconstruction over spatial graph controls

We next used the flux-relaxation model to compare how well the structural connectome and two graphs based on spatial proximity describe the recorded brain activity. We analyzed MEG recordings from the Human Connectome Project (HCP) motor task^[38]^, aligned to movement onset using electromyography (EMG). We focus on the period from 100 ms before to 900 ms after movement onset, which includes the movement and the response that follows it.

We reconstructed activity in the cortex and averaged it within the 100 regions of the Schaefer2018 parcellation^[39]^. Averaging trials from runs 10 and 11 within each participant and condition gives a time series *X*_ROI_(*t*) for each region. We then fitted these signals using three networks: the structural connectome, an exponential distance rule (EDR) network, and a local geometric graph (Fig. 5). Each network enters the same dynamical model through its graph Laplacian. We repeated the fits across 11 nonoverlapping frequency intervals from 0.5 to 80 Hz, filtering the full trial-averaged signals before selecting the fitting window (see Methods).

All three graphs were fitted to the same regional signals, using all 99 nonconstant graph modes and the same number of fitted parameters. We measured reconstruction accuracy using *R*^2^, with higher scores indicating better fits. Scores were calculated on the same data used to fit the model, then averaged across the four motor conditions within each of the 51 participants.

At 100 parcels, the structural connectome fits the recorded signals better on average than either spatial graph control between 2 and 13 Hz (Fig. 3). The advantage is largest at 4–6 and 6–9 Hz and smaller at 2–4 and 9–13 Hz. At 6–9 Hz, the mean improvement in *R*^2^ is 0.049 over EDR and 0.062 over the local graph (Supplementary Table S3). At higher frequencies, the differences between graphs are small and all three graphs fit poorly. Examples of recorded and fitted signals from individual regions show where the model captures the response and where differences remain (Fig. S5).

**Fig. 3.**
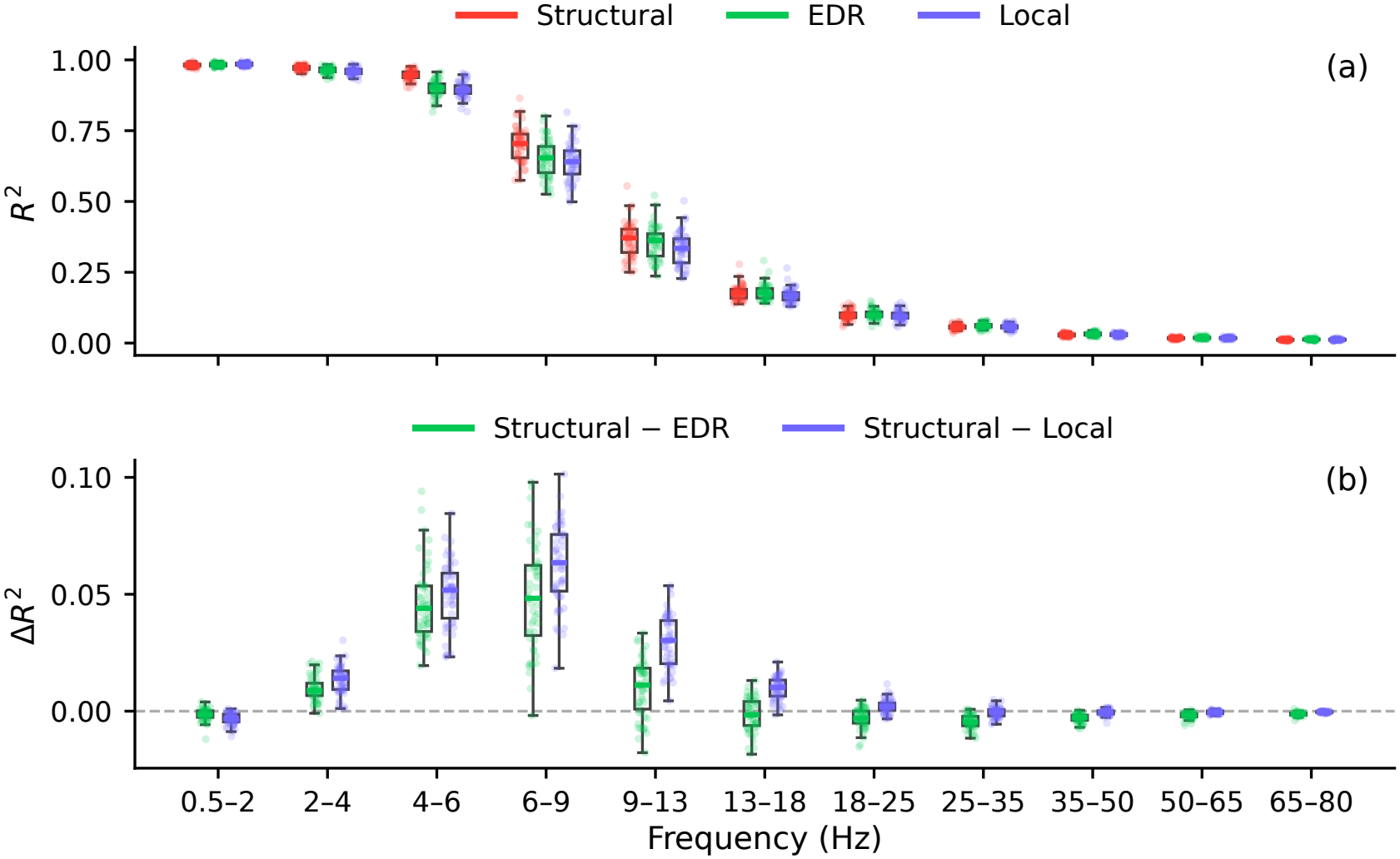
Reconstruction accuracy across frequencies. (a) In-sample *R*^2^ for each graph. (b) Paired differences 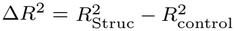. Each condition is fitted to the response pooled across runs 10 and 11. Points show 51 participants after averaging the four motor conditions within each participant (Schaefer2018 100-ROI parcellation). Boxes show medians and interquartile ranges, with whiskers extending to the most extreme observations within 1.5 interquartile ranges.

At 0.5–2 Hz, all three graphs fit the signals well, with slightly lower mean scores for the structural graph than for either control. These high scores should be interpreted in the context of the 1-s fitting window, which captures only a short segment of the slowest fluctuations.

We also varied the number of graph modes from 1 to 99, keeping the 100-parcel parcellation fixed and using equal mode counts across graphs. Across the four frequency intervals between 2 and 13 Hz, the structural advantage is largest when only part of the mode set is included (Fig. 4). It decreases as more modes are added beyond this point, but remains positive with all 99 modes. The better structural fits are therefore not confined to using the full set of modes.

**Fig. 4.**
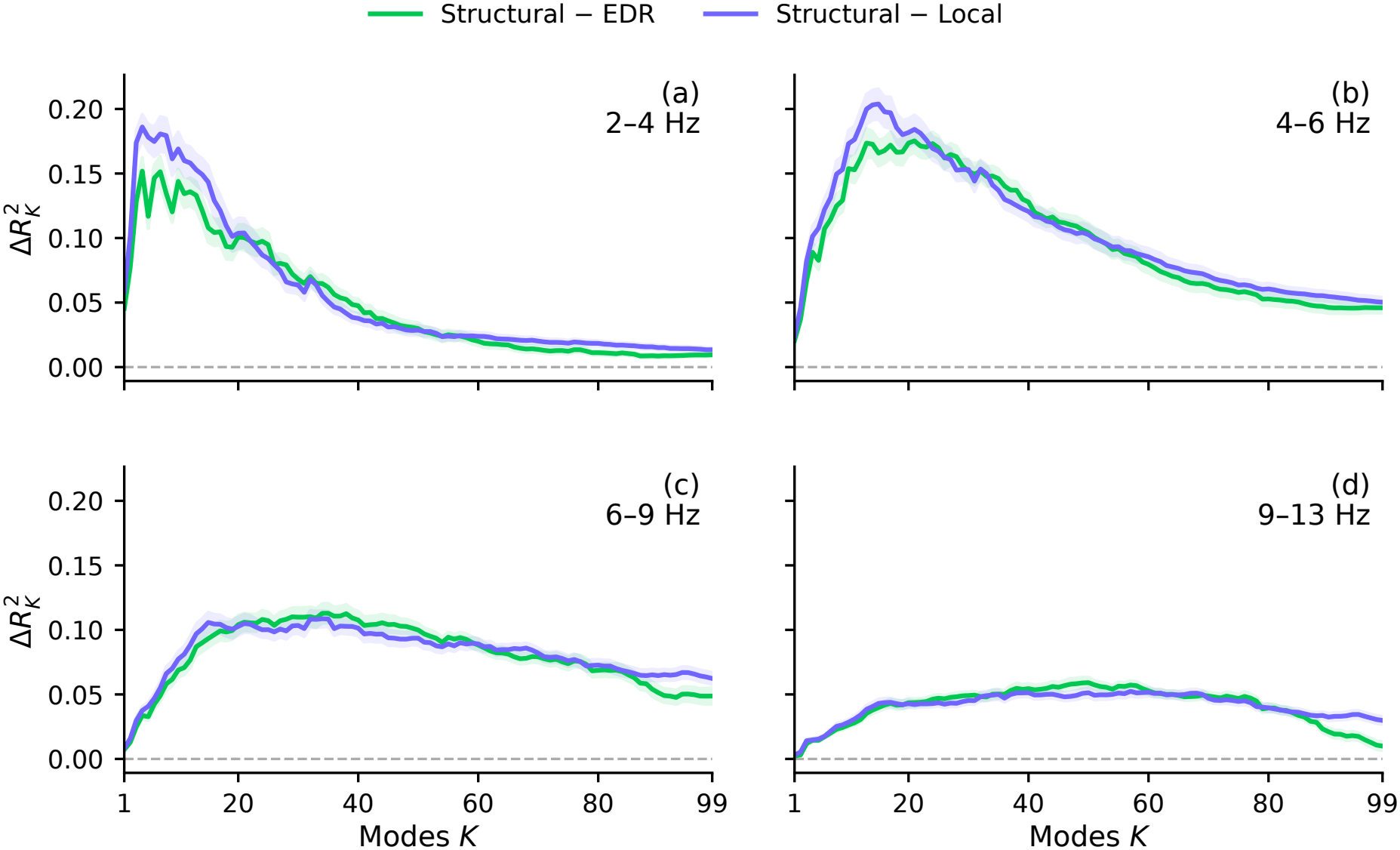
Structural advantage as more graph modes are included. Paired differences 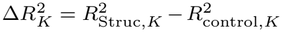 for *K* retained modes (Schaefer2018 100-ROI parcellation), fitted to responses pooled across runs 10 and 11. Lines show means across 51 participants after averaging the four motor conditions within each participant. Shading shows pointwise 95% participant-bootstrap intervals.

**Fig. 5.**
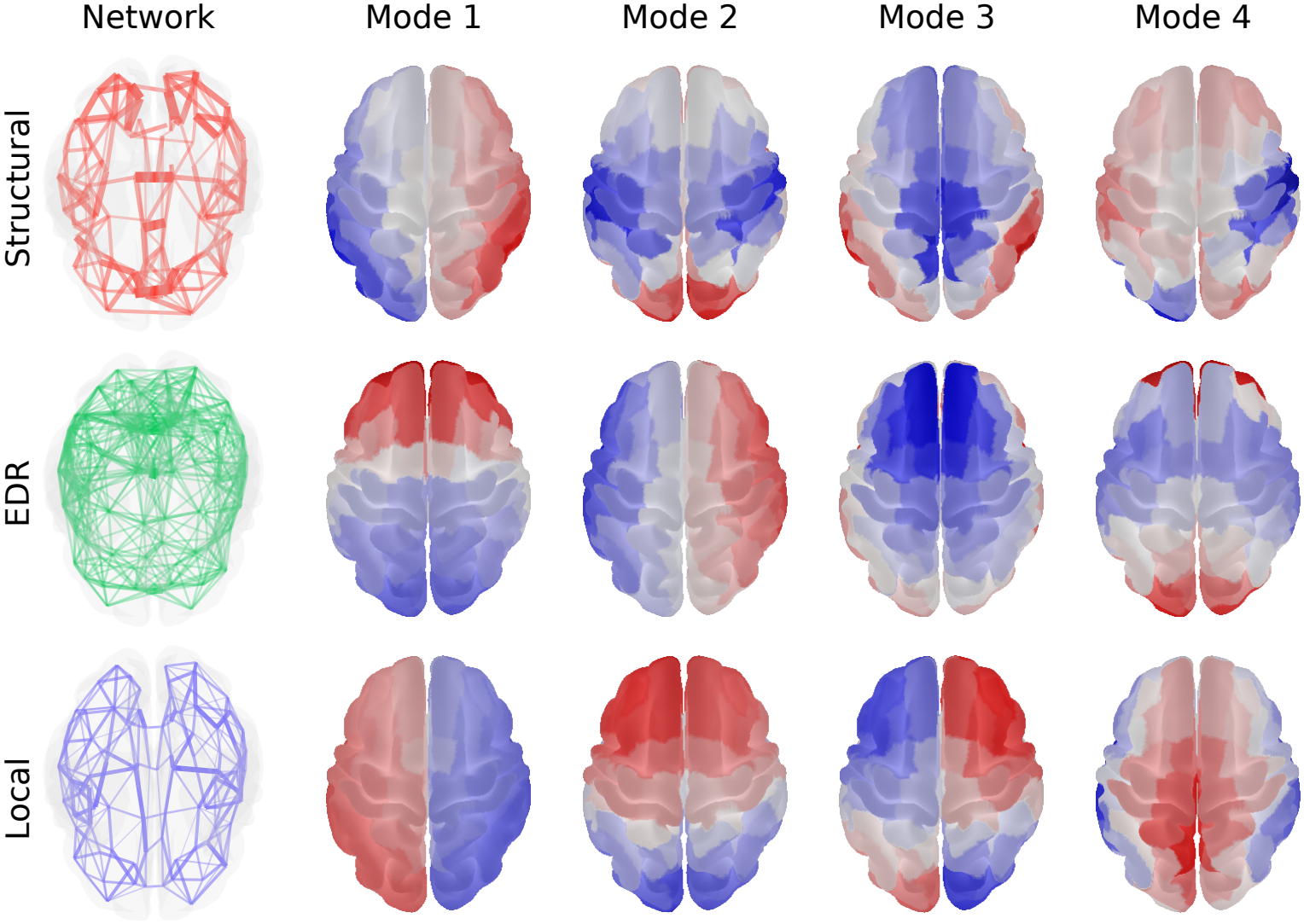
Connectivity architectures and Laplacian eigenmodes for the three network models. Rows show the structural connectome, the exponential distance rule (EDR) graph, and the local graph (Schaefer2018 100-ROI parcellation). The left column visualizes each network on the cortical surface using ROI centroids; for clarity, edges are thresholded for display in the structural and EDR networks. The remaining columns show the first four retained eigenmodes of the corresponding combinatorial Laplacian, mapped to the cortical surface. Mode maps use a common symmetric color scale across networks.

At 200 and 400 parcels, the structural graph retains higher mean scores than the local graph across 2–13 Hz (Figs. S3–S4). Its advantage over EDR becomes smaller, however, and the comparison reverses in some bands: EDR fits better at 9–13 Hz with 200 parcels and at 6–13 Hz with 400 parcels. At 400 parcels, the structural graph retains a small mean advantage over EDR at 2–6 Hz, where all three graphs fit the signals closely.

### Understanding the structural advantage

To assess the contribution of the temporal constraints, we compared the dynamical fits at 100 parcels with fits in which each mode’s amplitude can vary freely at every time point. With all 99 modes included, the three graphs span the same set of regional signals and give equal fits when the amplitudes are unrestricted. Constraining the modal time courses to follow the graph telegrapher equation reduces fit quality for all three graphs, but the structural graph retains higher mean scores than both controls at 2–4 and 4–8 Hz (Fig. S9). With the full mode set, the advantage therefore arises from how the graph modes are coupled to temporal dynamics.

We also examined how well the model describes the time courses of individual graph modes, using the same frequency intervals and fitting window as in the regional analysis. We calculated *R*^2^ for each mode and averaged these scores with equal weight. Because each graph defines its own modal coordinates, these scores describe fit quality within each graph’s representation. The regional analysis provides the comparison against the same recorded signals. Mean modal scores are higher for the structural graph than for both controls across the four intervals between 2 and 13 Hz at all three parcellation resolutions (Figs. S6–S8), although the differences decrease at finer resolutions.

To examine the role of regional assignment, we randomly relabelled the graph nodes. The random relabellings preserve each graph’s connections, weights, and spectrum while changing their regional assignment and the corresponding connection lengths. At 4–8 Hz with 20 modes, relabelling produces a small, uncertain decrease in mean structural fit. It improves the mean EDR fit and produces no clear change for the local graph (Fig. S10). In this setting, approximately 90% of the advantage over EDR and 97% of the advantage over the local graph remain when both graphs are relabelled (Supplementary Table S7A). This suggests that overall network properties contribute to the observed advantage.

We then examined how the temporal waveform contributes to the structural advantage. We randomized the Fourier phases of the trial-averaged signals, applying the same phase change to every region at each frequency. This changes the waveform and its alignment to movement onset while preserving each region’s power spectrum and the phase differences between regions over the full epoch. After refitting all three graphs, the structural graph still gives higher mean regional scores than both controls across 2–13 Hz, with some differences larger than in the original responses (Fig. S11). These results suggest that spectral properties preserved by the randomization contribute to the structural advantage, which remains even when the original event-aligned waveform is changed.

Finally, we tested whether the fitted relaxation time could be reused across motor conditions within the same participant. Keeping this timescale fixed, we refitted the remaining coefficients to the target condition. Structural fit decreases only slightly, and the structural graph retains higher mean scores than both controls in all four intervals between 2 and 13 Hz (Fig. S12). The structural advantage also remains under each tested change to filter order, fitting-window duration, and fitting-window placement (Fig. S13).

## Discussion

At 100 parcels, event-locked MEG responses from the HCP motor task reveal a low-frequency regime in which the structural connectome provides closer in-sample fits to transient trajectories than the two tested geometry-based graph controls. This advantage is strongest between 4 and 9 Hz, smaller at 2–4 and 9–13 Hz, and weak at higher frequencies, where all three graphs fit poorly. It remains across the tested analysis settings and when the relaxation time is transferred between motor conditions. These findings illustrate a trajectory-level use of graph modes: graph operators are compared through the fitted temporal evolution of evoked responses, not only through spatial correspondence.

Conceptually, the model introduces finite-relaxation transport by assigning a relaxation timescale to edge fluxes rather than to node states. Coupling a discrete continuity law to a discrete Maxwell-Cattaneo constitutive relation yields a graph telegrapher equation, providing a simple mathematical route from diffusive redistribution to wave-like transient relaxation on networks. In this framework, oscillatory transients emerge from the interaction between a single effective timescale and the Laplacian spectrum of the graph.

The fitted relaxation time *τ*^*^ should be interpreted as an effective parameter of the model rather than as a direct estimate of microscopic conduction delay. Because the fits are performed after source reconstruction, parcellation, leakage-aware mapping, and band-limited preprocessing, *τ*^*^ reflects an aggregate coarse-grained dynamical timescale rather than a microscopic physiological constant. Likewise, poor fits at higher frequencies do not show that fast activity is less influenced by anatomical connectivity.

The graph telegrapher equation contains first-order Laplacian diffusion^[17]^ as a formal fast-relaxation limit, but comparing the two models’ fits requires accounting for differences in temporal order, initial-condition structure, modal basis functions, and their interaction with band-limited preprocessing and the MEG observation model. By applying the same finite-relaxation model to every graph, we can examine how the graph operator affects the fit. Extending this analysis to diffusion, delayed, or forced models would require accounting for the differences in their formulations and fitting procedures.

Two adjacent lines of work inform the present approach. First, the model fits into a growing family of network communication frameworks that frame structure-function relations as dynamical processes propagating along the connectome^[10–12]^. Recent work has shown that communication models on dMRI connectomes can capture the millisecond-scale propagation of direct electrical stimulation^[13]^. Our analysis asks a complementary question: whether a connectome-based graph operator can account for non-invasive event-locked response trajectories. Recent human intracranial recordings combined with diffusion MRI have also shown that propagation timing is not determined by Euclidean distance alone, but is shaped by white-matter architecture and functional network organization^[40]^. Second, geometric eigenmodes of the cortical surface have been shown to account parsimoniously for many functional patterns previously attributed to interregional connectivity^[14]^. Our controls compare the structural connectome with a distance rule and local geometric proximity. They operate on graphs of interregional connections rather than directly fitting cortical-surface eigenmodes, and are therefore complementary to, rather than a direct test of, surface-eigenmode formulations. More broadly, the graph telegrapher equation is a discrete analogue of the continuum wave equations used in neural field theory^[25,26]^, and connects naturally to the literature on cortical traveling waves^[7]^.

With all 99 retained modes, the three graphs span the same observation space and give equal fits when the modal time courses are unrestricted. The structural advantage emerges when these time courses follow the graph telegrapher equation (Fig. S9). It also persists, and is sometimes larger, after phase randomization preserves the full-epoch auto- and cross-spectra while changing the waveform (Fig. S11). Together, these results suggest that the structural graph’s temporal dynamics are better suited to spectral properties of the movement-onset-locked averages that remain after randomization. Furthermore, relabelling graph nodes produces only a small, uncertain reduction in structural fit at 20 modes and 4–8 Hz (Supplementary Section S6). This indicates that the advantage is not exclusively determined by the anatomical assignment of connections, but also reflects network-level properties preserved under relabelling. The present comparisons do not establish which specific properties are responsible.

The relative fit also depends on parcellation resolution. At finer parcellations, EDR gives closer fits in some frequency bands, while the structural graph continues to fit better than the local graph across 2–13 Hz. Thus, the advantage over the spatial controls varies with both frequency and resolution.

These comparisons describe how well the model reconstructs the observed responses within a short window around movement onset. Reconstruction quality is measured on the trajectories used to fit the response coefficients, including when the relaxation time is taken from another motor condition. The linear, coarse-grained model represents activity through unforced redistribution of a conserved latent quantity, providing an effective description of responses that may include ongoing neural input. This conservation assumption applies to the model variable and does not imply that signed MEG amplitude is conserved. Using a single global *τ* also simplifies the known heterogeneity in cortico-cortical conduction, which can involve different delays along different connections^[7,23]^.

Overall, our findings identify a low-frequency regime in which the structural connectome provides a better dynamically constrained representation of movement-related trajectories than the two tested spatial graph controls at 100 parcels. The supporting analyses indicate that this advantage depends on the interaction between network properties and the imposed temporal dynamics, rather than exclusively on the anatomical assignment of connections to cortical regions. These results highlight the value of comparing graph operators through their capacity to describe transient trajectories, beyond static spatial correspondence. The framework could be extended to other event-locked paradigms, including sensory- and TMS-evoked responses^[3,8,9]^, or direct electrical stimulation^[4,13]^.

## Methods

### Source reconstruction

We use preprocessed HCP Motor Task MEG recordings from the 51 participants with available recordings in the dataset used here. For each participant, condition, and run, we reconstruct cortical source activity using the FieldTrip toolbox^[41]^. We retain the supplied EMG-locked preprocessed trials from both runs. Retained trial counts and processing details are given in Supplementary Section S1 and Table S1. Source signals are obtained by applying linearly constrained minimum variance (LCMV) beamforming^[42]^ to the sensor-space recordings *Y* ^(*l*)^(*t*), where *l* indexes trials,

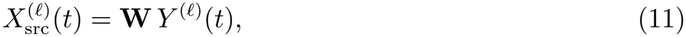

where **W** (sources × sensors) is the spatial filter (inverse operator) for each participant, condition, and run.

The spatial filters are computed from each subject’s forward model, consisting of the head model and source grid, together with each run’s sensor geometry, corresponding lead fields, and sensor covariance estimated from the preprocessed data (demeaned, detrended, and band-pass filtered from 0.5 to 100 Hz). LCMV beamforming uses 5% covariance regularization, fixed source orientation, and unit-gain normalization. For each participant and condition, the maximum-power source orientations and lead-field depth-normalization factors are estimated from run 10 and held fixed for run 11, giving the two runs common signed source coordinates and amplitude units. Each run retains its own covariance and spatial filters. Covariance and demeaning use the full epochs of the selected condition. No additional prestimulus baseline subtraction is applied to the fitted parcel signals.

We then transform the source-grid time series into parcel signals by applying a parcellation operator **P** (parcels × sources),

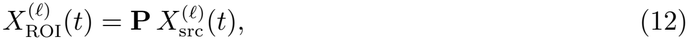

where **P** averages source activity within each parcel of the Schaefer2018 atlas. For each participant and task condition, parcel time series are time-locked to the EMG-defined movement onset and averaged across all retained trials from both runs. With *n*_*r*_ trials in run *r* ∈ {10, 11} and *n*_trials_ = *n*_10_ + *n*_11_,

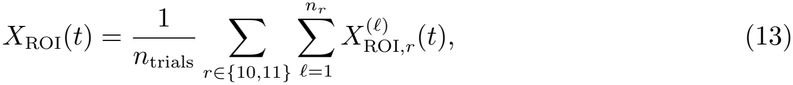

yielding one task-evoked parcel-level response per participant and condition. Trials from both runs receive equal weight in the pooled response for each participant and condition.

### Parcellation and leakage-aware mapping

Because MEG source reconstruction introduces spatial mixing between nearby sources, model predictions should be compared with the data in the same observation space in which the parcel signals are measured. To account for this, we perform model fitting in a leakage-aware framework^[43]^. For a linear forward and inverse pipeline, the reconstructed sources within each run satisfy

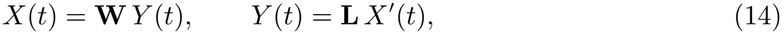

where *X*^*′*^(*t*) is the original unobserved source activity on the source grid, **L** denotes the forward operator (lead-field matrix), and *X*(*t*) is the reconstructed estimate obtained after applying the inverse operator **W**. The overall mapping from true source activity to reconstructed estimates is given by the resolution matrix^[44]^

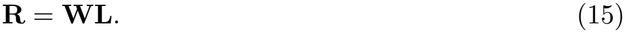

If a model produces a latent source-level state 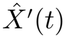, the signal directly comparable with reconstructed MEG sources is

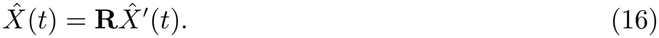

For parcel-level analyses, each run’s effective mixing is mapped to ROI space,

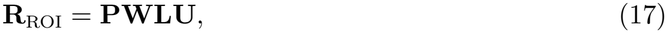

where **P** (parcels × sources) averages source activity within each parcel, and **U** (sources × parcels) maps parcel signals to source space under the assumption of spatially uniform activity within each parcel, yielding **PU** = **I**. For the pooled response, we combine the run-specific resolution matrices **R**_ROI,*r*_ using the same trial-count weights used to average the recorded signals in Eq. (13),

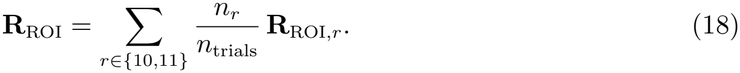

This is equivalent to applying each run’s mixing to the same model response and averaging the predictions. Model predictions are then compared with recorded parcel signals only after applying the corresponding ROI-level mixing,

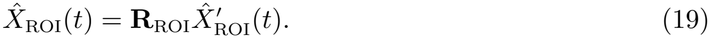

Applying the same resolution matrix to every graph places their predictions in the observation space of the recorded parcel signals. This accounts for the spatial mixing represented by the matrix, although other reconstruction effects may remain. The spatial structure of leakage at the source and parcel levels is shown in Supplementary Fig. S1 and Supplementary Fig. S2.

### Network models

We compare three connectivity models on the same set of cortical ROIs, each fitted with the same dynamical model. These graphs represent local neighbourhood connectivity, dense connectivity governed by distance, and anatomical wiring that includes both local and long-range connections. For each model, we construct the combinatorial Laplacian from a weighted adjacency matrix **A** as

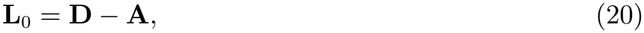

where **D** is the diagonal strength matrix with entries *D*_*ii*_ = ∑_*j*_ *A*_*ij*_. Prior to forming **L**_0_, adjacency matrices are symmetrized, negative values are clipped to zero, and self-couplings are removed (*A*_*ii*_ = 0). Thus, all comparisons are performed using Laplacians of symmetric graphs with nonnegative weights.

The three network models are:

1. Structural connectome (**L**_Struc_): a parcel-level, group-averaged weighted adjacency derived from dMRI tractography and obtained from the ENIGMA Toolbox^[34]^. The same reference graph is used for every MEG participant.
2. Exponential distance rule (EDR) graph (**L**_EDR_): a distance-based graph whose couplings depend only on the Euclidean distance between ROI centroids. For *i* ≠ *j*, we set

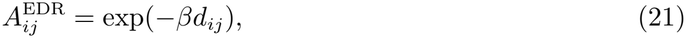

with centroid distance *d*_*ij*_ in millimeters and *β* = 0.12 mm^−1^, following previous studies^[14,45]^. This provides a wiring-cost baseline in which coupling decays smoothly with distance^[46]^.
3. Local graph (**L**_Local_): a sparse local graph constructed from the triangular pial-surface mesh within each hemisphere. Positive cotangent weights between mesh vertices are summed across parcel pairs. To connect the hemispheres, we join parcel pairs that are mutual nearest centroids among all other parcels, assigning the median positive within-hemisphere edge weight. This gives 5, 9, and 18 bridges at 100, 200, and 400 parcels, respectively. This yields a local geometric neighborhood network that serves as a baseline for local propagation without the long-range connections derived from tractography, while still respecting parcel proximity.

We rescale each control adjacency by a single positive multiplier so that its Laplacian satisfies 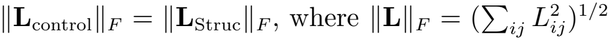. This rescaling sets a common overall coupling scale while preserving each control graph’s wiring rule. Density, strength distributions, and individual eigenvalues still differ between graphs. Supplementary Table S2 reports the spectral ranges. Figure 5 shows the graph architectures and their first four retained eigenmodes.

### Model fitting

For each participant, task condition, frequency interval, and network model, with *N* parcels treated as nodes, we fit Eq. (5) to the trial-averaged parcel time series in Eq. (13) over the fixed analysis window (−0.1, 0.9) s. The primary comparison uses 100 cortical parcels and 11 nonoverlapping frequency intervals between 0.5 and 80 Hz (Fig. 3). For each trial-averaged signal, we first apply a fourth-order Butterworth band-pass filter forward and backward to the full time series and only then restrict the signal to the analysis window. This avoids filtering directly on the cropped segment and reduces edge artifacts. Forward–backward filtering can nevertheless mix activity across movement onset. The primary relaxation-time search spans 0.001–10 s; numerical details are given in Supplementary Section S2.

Next, we diagonalize the selected Laplacian,

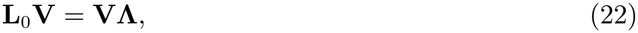

where the columns of **V** are the spatial eigenmodes and **Λ** contains their eigenvalues. All graphs are connected. We exclude the globally constant mode and retain the first *K* remaining modes in ascending eigenvalue order, each with two fitted temporal coefficients. Thus, the only nonlinear dynamical parameter shared across modes is the global relaxation time *τ* . The coefficients are estimated from the fitting window. Movement onset defines the temporal reference but does not impose an initial state or a forcing term.

We combine the modal time courses to reconstruct parcel activity and apply the parcel resolution matrix to account for spatial mixing introduced by source reconstruction,

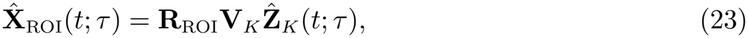

where **V**_*K*_ contains the retained modes and 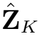 their fitted time courses.

For each candidate *τ*, we fit all mode coefficients together to minimize the squared error across parcels and time points. We then select the timescale that gives the smallest error,

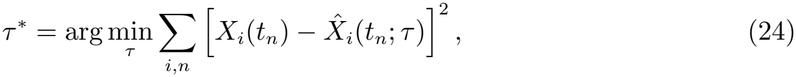

where *X*_*i*_(*t*_*n*_) is the observed signal in parcel *i* at time *t*_*n*_, and 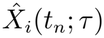 is its fitted signal.

After estimating *τ*^*^, we quantify reconstruction quality using the parcel-space coefficient of determination,

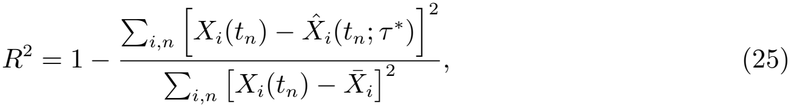

Where 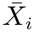 is the temporal mean of parcel *i* over the fitting window. This score measures the fraction of temporal variance explained across parcels. All candidate graphs use the same observed signals and denominator, providing a common basis for comparing their reconstructions.

Figure 3 uses all 99 retained modes. Figure 4 progressively includes 1 to 99 modes in four frequency intervals between 2 and 13 Hz. All graphs use the same spatial mode count and number of fitted parameters (198 linear coefficients and *τ* at full size). The coefficients and relaxation time are refitted for each *K*. These in-sample scores are evaluated on the same trajectories used to estimate the coefficients and relaxation time.

The supporting modal-space analysis uses the same 11 frequency intervals and a separate score, 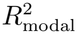, obtained by averaging fits to individual graph modes. Because the modal coordinates depend on the graph, this score differs from the common parcel-space *R*^2^ used here. The four motor-condition scores are averaged within each participant before comparing graphs (Figs. S6– S8). Fitting details for both analyses are given in Supplementary Section S2.

### Group-level summaries

For each participant, motor condition, frequency interval, and network model, the fitting procedure yields one relaxation time *τ*^*^ and one fit score *R*^2^. We first average the scores across the four motor conditions within each participant, so each participant contributes once to the group comparison. Figure 3a shows the resulting participant-level distributions as boxplots and individual points.

To compare models within participants, we compute paired differences in fit quality within each frequency band,

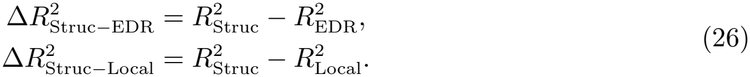

Positive values indicate a better fit for the structural connectome. Figure 3b shows the distribution of these paired differences across participants using the same boxplot summaries.

For the mode-count comparison (Fig. 4), we compute the paired differences at each number of retained modes and average across the four motor conditions within each participant. Lines show the mean across participants, and shaded regions show pointwise 95% intervals from 10,000 participant-bootstrap samples. Supplementary Table S3 reports means, medians, and pointwise intervals for the median of each full-mode contrast. These intervals are not adjusted for multiple comparisons. The participant is the sampling unit throughout, so motor conditions from the same participant are kept together.

## Data Availability

The processed two-run data and accompanying materials are available on Zenodo at 10.5281/zenodo.24335696. The original Human Connectome Project (HCP) datasets analysed during the current study are publicly available from the HCP database under the applicable HCP data use terms and therefore are not deposited in this repository.

## Code Availability

The code for replicating the two-run results and figures is available at github.com/llui2/meg-transient-dynamics and on Zenodo at 10.5281/zenodo.24335696.

## Acknowledgments

This work was supported by the Spanish MICIU grant PID2024-158120NB-C21. A.A. also acknowledges partial financial support from the ICREA Academia. L.T.-H. acknowledges financial support from the Diputació de Tarragona and the Universitat Rovira i Virgili (2023PMF-PIPF-21), and from the Aurora Mobility Fund under the Aurora Incentive Research Collaboration 2025 call.

Data were provided in part by the Human Connectome Project, WU-Minn Consortium (Principal Investigators: David Van Essen and Kamil Ugurbil; 1U54MH091657) funded by the 16 NIH Institutes and Centers that support the NIH Blueprint for Neuroscience Research; and by the McDonnell Center for Systems Neuroscience at Washington University.

## Author Contributions

L.T.-H. contributed to the conceptualization, methodology, formal analysis, software development, writing the original draft, and manuscript review and editing. L.P. and A.A. contributed to the conceptualization, methodology, writing the original draft, and manuscript review and editing.

## Supplementary Material

### Section S1. Data, source reconstruction, and leakage

#### Data

We use HCP motor-task runs 10 and 11 from 51 participants, retaining the supplied EMG timing and artifact rejection. Four conditions per participant give 204 pooled responses at each resolution (100, 200, and 400 parcels). Table S1 reports retained trial counts. The 2.4-s epochs are sampled at approximately 508.6 Hz; the fitting window contains 509 samples.

#### Source reconstruction

We follow the source-reconstruction procedure in the main Methods. Sensor trials are demeaned and detrended over the full epoch before applying a fourth-order, two-pass Butterworth filter at 0.5–100 Hz, without additional trial padding. Individual trials and run-specific reconstructions are retained.

#### Band filtering

The forward–backward band filter described in the main Methods uses an odd reflection of 27 samples at each full-epoch edge. Filtering the full epoch before cropping reduces window-edge effects. Forward–backward filtering can nevertheless mix activity across movement onset. Section S9 reports filter-order and fitting-window sensitivity.

**Table S1.** Retained trial counts per participant and condition, reported as median [minimum, maximum]. Runs 10 and 11 supply 15,362 and 15,006 trials, respectively (30,368 in total). Combining the runs gives 204 participant–condition responses from 51 participants, each with all four conditions.

| Condition | Recordings | Run 10 | Run 11 | Combined |
|---|---|---|---|---|
| Left hand | 51 | 78 [56, 80] | 77 [60, 80] | 152 [133, 160] |
| Right hand | 51 | 79 [50, 80] | 75 [47, 80] | 152 [105, 160] |
| Left foot | 51 | 78 [63, 80] | 76 [56, 80] | 150 [123, 160] |
| Right foot | 51 | 77 [20, 80] | 76 [10, 80] | 151 [30, 160] |

#### Source and parcel leakage

Figure S1 shows that source-level leakage is largest near the reference source and decreases with Euclidean distance. Figure S2 shows that, after parcellation, leakage remains structured and decreases with graph distance between parcels. These analyses motivate comparing model predictions and recorded data in the same leakage-aware observation space.

**Fig. S1.**
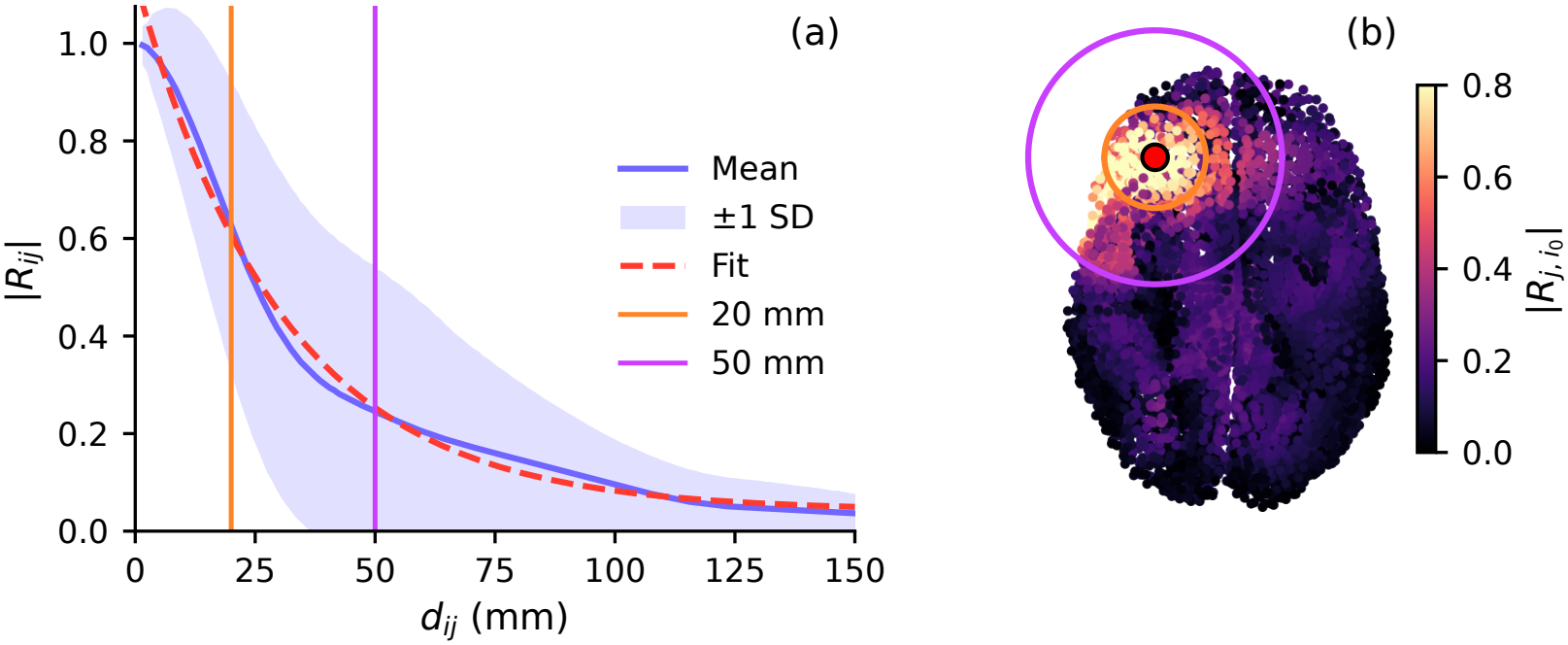
Spatial decay of source leakage in MEG beamformer reconstruction. (a) Absolute off-diagonal source-resolution entries |*R*_*ij*_| versus Euclidean distance for participant 104012, left hand, using the trial-count-weighted resolution matrix from runs 10 and 11. The curve shows the mean across source pairs, shading shows one standard deviation, and the dashed curve is an exponential fit. (b) Leakage from the reference source marked in red, shown by its column of the resolution matrix. Vertical lines in (a) and circles in (b) mark distances of 20 and 50 mm.

**Fig. S2.**
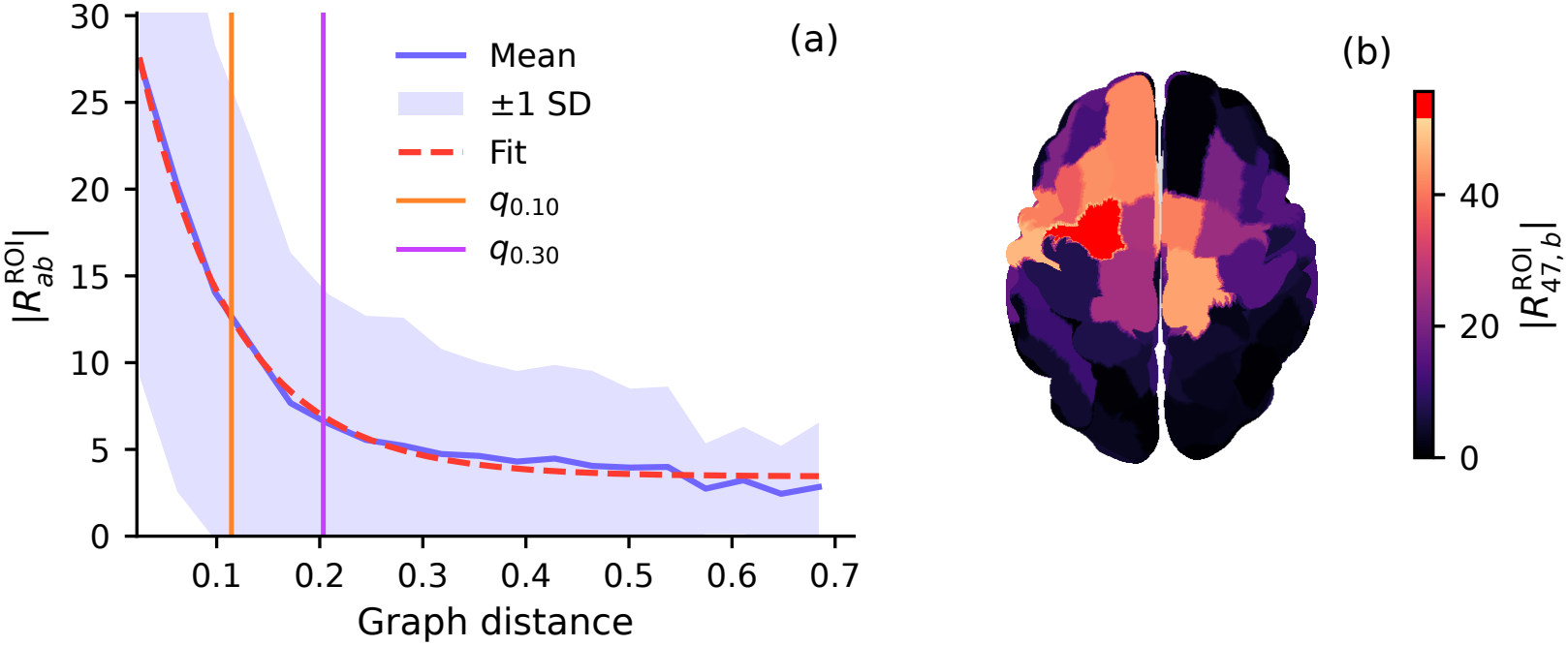
Parcel leakage versus graph distance. Absolute parcel-resolution entries 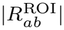 for participant 104012, left hand, pooled across runs 10 and 11 (Schaefer2018 100-ROI parcellation). Distance is the shortest path on the EDR graph, with inverse connection weights as edge lengths. (a) Mean across parcel pairs, with shading showing one standard deviation and a dashed exponential fit. Vertical lines mark the 10th and 30th distance percentiles. (b) Leakage into the reference parcel marked in red, shown by its row of the resolution matrix.

### Section S2. Graph construction and model fitting

#### Graph construction

Graphs are constructed and rescaled as described in the main Methods; Table S2 reports their spectral ranges. For the local graph, the median positive within-hemisphere edge weight used for interhemispheric bridges is calculated before rescaling, counting each undirected edge once.

**Table S2.** Frobenius norms and spectral ranges of the graph operators. All graphs are connected, with one zero eigenvalue. At each parcellation scale, the EDR and local Laplacians have the structural Laplacian’s Frobenius norm, shown once per parcellation; their individual eigenvalues and density differ.

| Parcels | Graph | ‖*L*‖<sub>*F*</sub> | *λ*<sub>2</sub> | *λ*<sub>*N*</sub> |
|---|---|---|---|---|
| 100 | Structural | 1675 | 32.0 | 348 |
|  | EDR |  | 10.2 | 436 |
|  | Local |  | 2.07 | 362 |
| 200 | Structural | 2385 | 18.8 | 349 |
|  | EDR |  | 9.85 | 337 |
|  | Local |  | 1.35 | 381 |
| 400 | Structural | 3210 | 10.1 | 396 |
|  | EDR |  | 8.36 | 282 |
|  | Local |  | 0.996 | 379 |

#### Fitting the parcel signals

We use the parcel-space objective and leakage-aware reconstruction defined in the main Methods. For each candidate *τ* , the 2*K* temporal coefficients are fitted jointly by least squares without regularization or inversion of the resolution matrix.

#### Timescale search

We evaluate 257 logarithmically spaced timescales over 0.001–10 s and refine up to four local maxima of *R*^2^, with tolerance 10^−8^ in log *τ* . We retain the best grid or refined solution, including the bounds. We normalize the spatial and temporal basis columns before solving for the coefficients and exclude failed solves.

#### Fitting individual graph modes

We estimate mode time courses by solving the system defined by **R**_ROI_**V**_*N*−1_ in least squares. Singular values below *Nϵ*_mach_*σ*_max_ are discarded, where *ϵ*_mach_ is machine precision and *σ*_max_ is the largest singular value. We then fit two temporal coefficients per retained mode and one shared *τ* ∈ [0.01, 1] s. Dividing each mode’s squared error by its temporal variance gives low- and high-variance modes equal weight in the optimization.

Modes with almost no variation are excluded from this optimization. The variance threshold is 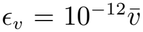, where 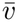 is the mean variance across modes; machine epsilon replaces *ϵ*_*v*_ if 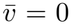. We optimize the shared timescale by bounded least squares, starting at 0.12 s, with function, parameter, and gradient tolerances of 10^−8^. The final score averages all *N* − 1 retained-mode scores,

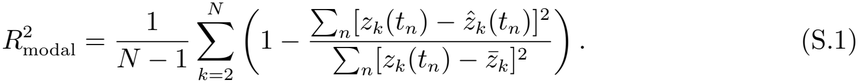

A mode whose denominator is below *ϵ*_*v*_ receives a score of zero. The mode amplitudes and variance weights depend on the graph, so these scores describe fit quality within each graph’s representation. The primary parcel-space analysis compares reconstructions of the same recorded signals.

#### Numerical checks

Directly recomputed scores and independent reference fits agree with the fitted objective within 10^−6^ in the four validation bands. No observed fit in these bands reaches a timescale bound. At 100 parcels, the modal observation mappings have full column rank but are poorly conditioned, making recovered amplitudes sensitive to numerical errors. The primary parcel-space fit avoids this inversion.

#### Group summaries

Filtering correlates the 509 samples per parcel. Group summaries use participants as the sampling unit, as described in the main Methods.

### Section S3. Regional reconstructions across parcellations

Table S3 reports the mean structural advantages, medians, and pointwise intervals for the medians at 100 parcels (main Fig. 3).

**Table S3.** Paired structural advantages corresponding to main Figure 3. All values are 100 Δ*R*^2^, in percentage points of explained variance. Conditions are averaged within each of 51 participants. Pointwise intervals for the median use 10,000 participant-bootstrap samples, without adjustment for multiple comparisons.

| Band (Hz) | Contrast | Mean | Median | Median 95% interval |
|---|---|---|---|---|
| 0.5–2 | Structural − EDR | −0.15 | −0.15 | [−0.21, −0.04] |
| 0.5–2 | Structural − Local | −0.33 | −0.32 | [−0.39, −0.22] |
| 2–4 | Structural − EDR | 0.96 | 0.88 | [0.77, 0.97] |
| 2–4 | Structural − Local | 1.34 | 1.41 | [1.14, 1.51] |
| 4–6 | Structural − EDR | 4.60 | 4.40 | [3.75, 4.84] |
| 4–6 | Structural − Local | 5.03 | 5.18 | [4.78, 5.38] |
| 6–9 | Structural − EDR | 4.87 | 4.83 | [3.86, 5.95] |
| 6–9 | Structural − Local | 6.24 | 6.35 | [5.58, 6.96] |
| 9–13 | Structural − EDR | 1.00 | 1.11 | [0.64, 1.64] |
| 9–13 | Structural − Local | 2.99 | 3.03 | [2.49, 3.43] |
| 13–18 | Structural − EDR | −0.16 | −0.16 | [−0.47, 0.17] |
| 13–18 | Structural − Local | 0.97 | 1.02 | [0.83, 1.17] |
| 18–25 | Structural − EDR | −0.29 | −0.30 | [−0.38, −0.05] |
| 18–25 | Structural − Local | 0.20 | 0.19 | [0.12, 0.27] |
| 25–35 | Structural − EDR | −0.45 | −0.47 | [−0.53, −0.35] |
| 25–35 | Structural − Local | −0.06 | −0.03 | [−0.13, 0.03] |
| 35–50 | Structural − EDR | −0.30 | −0.27 | [−0.32, −0.21] |
| 35–50 | Structural − Local | −0.06 | −0.05 | [−0.09, −0.02] |
| 50–65 | Structural − EDR | −0.19 | −0.18 | [−0.20, −0.13] |
| 50–65 | Structural − Local | −0.05 | −0.05 | [−0.08, −0.03] |
| 65–80 | Structural − EDR | −0.13 | −0.13 | [−0.15, −0.10] |
| 65–80 | Structural − Local | −0.04 | −0.04 | [−0.04, −0.03] |

#### Parcellation resolution

Figures S3 and S4 repeat the main Figure 3 comparison using the Schaefer2018 200-ROI and 400-ROI parcellations. At each resolution, all graphs are fitted to the same regional signals using the procedures in Sections S1 and S2, with 199 retained modes at 200 parcels and 399 at 400 parcels, excluding the global constant. Scores are averaged over the four conditions within each participant. The short fitting window also limits interpretation of the 0.5–2 Hz results at these resolutions.

The structural advantage over EDR narrows at finer parcellations and reverses in some frequency bands, whereas the advantage over the local graph remains positive across 2–13 Hz (Figs. S3–S4; main Results).

**Fig. S3.**
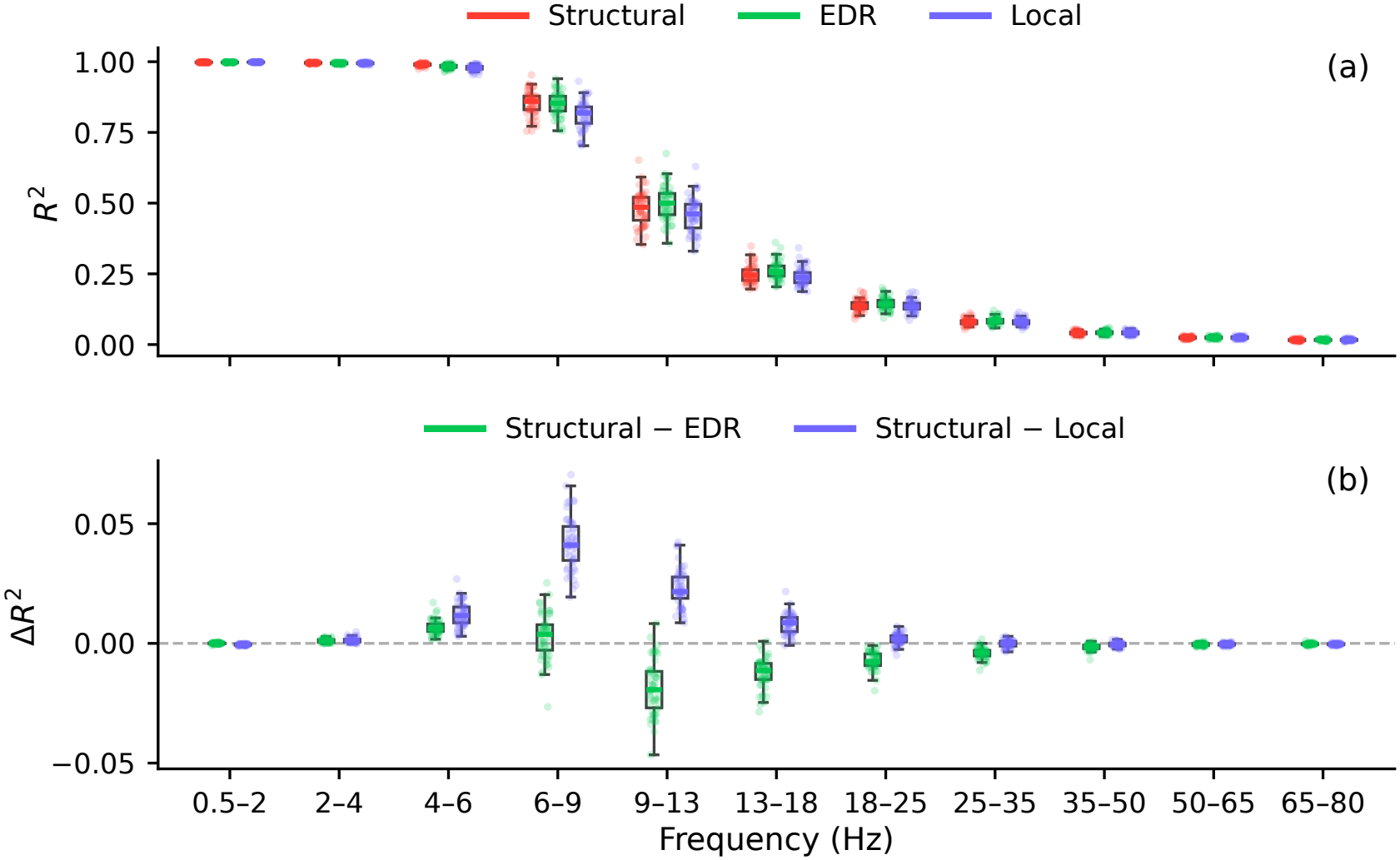
Reconstruction accuracy across frequencies at 200 parcels. (a) In-sample *R*^2^ for each graph, using all 199 retained modes. (b) Paired differences 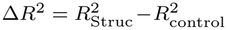. Points show 51 participants, averaging four condition scores within each participant. Responses pool runs 10 and 11 (Schaefer2018, 200 parcels). Boxes show medians and interquartile ranges; whiskers reach the most extreme observations within 1.5 interquartile ranges.

**Fig. S4.**
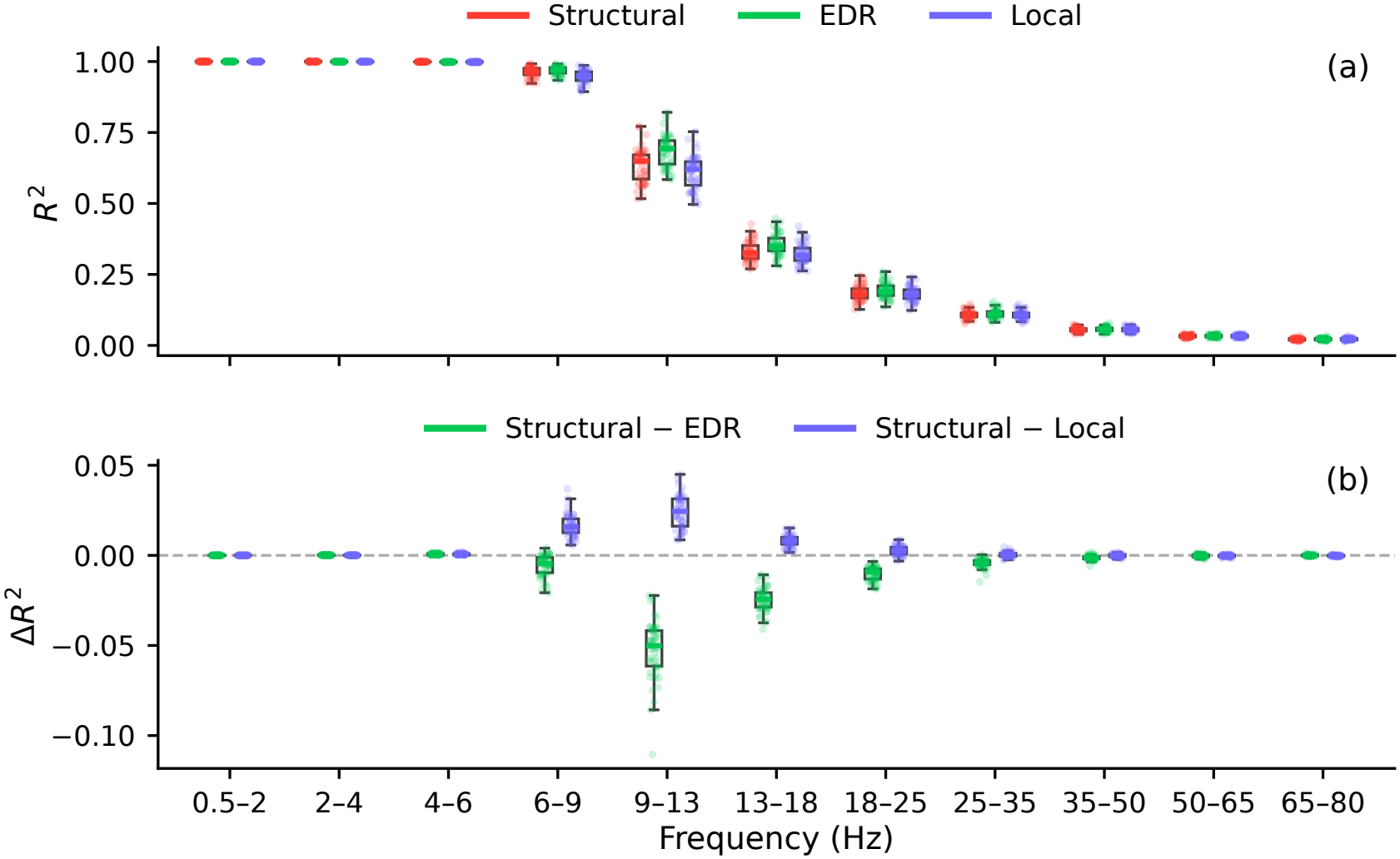
Reconstruction accuracy across frequencies at 400 parcels. (a) In-sample *R*^2^ for each graph, using all 399 retained modes. (b) Paired differences 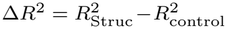. Points show 51 participants, averaging four condition scores within each participant. Responses pool runs 10 and 11 (Schaefer2018, 400 parcels). Boxes show medians and interquartile ranges; whiskers reach the most extreme observations within 1.5 interquartile ranges.

#### Observed and fitted trajectories

Fig. S5 shows the observed and fitted parcel trajectories, together with their residuals. We first select the left-hand recording with median signal variance, averaged across parcels and the four bands. Within each band, we then select the parcel with median temporal variance. Selection is independent of fit scores.

Within each row, observations, fits, and residuals are all scaled by the maximum absolute observed amplitude of that parcel. The model minimizes error across all parcels, so the fit to an individual parcel can differ from the overall reconstruction quality. The residuals show temporal structure that remains unexplained, particularly at later times in the higher-frequency intervals.

**Fig. S5.**
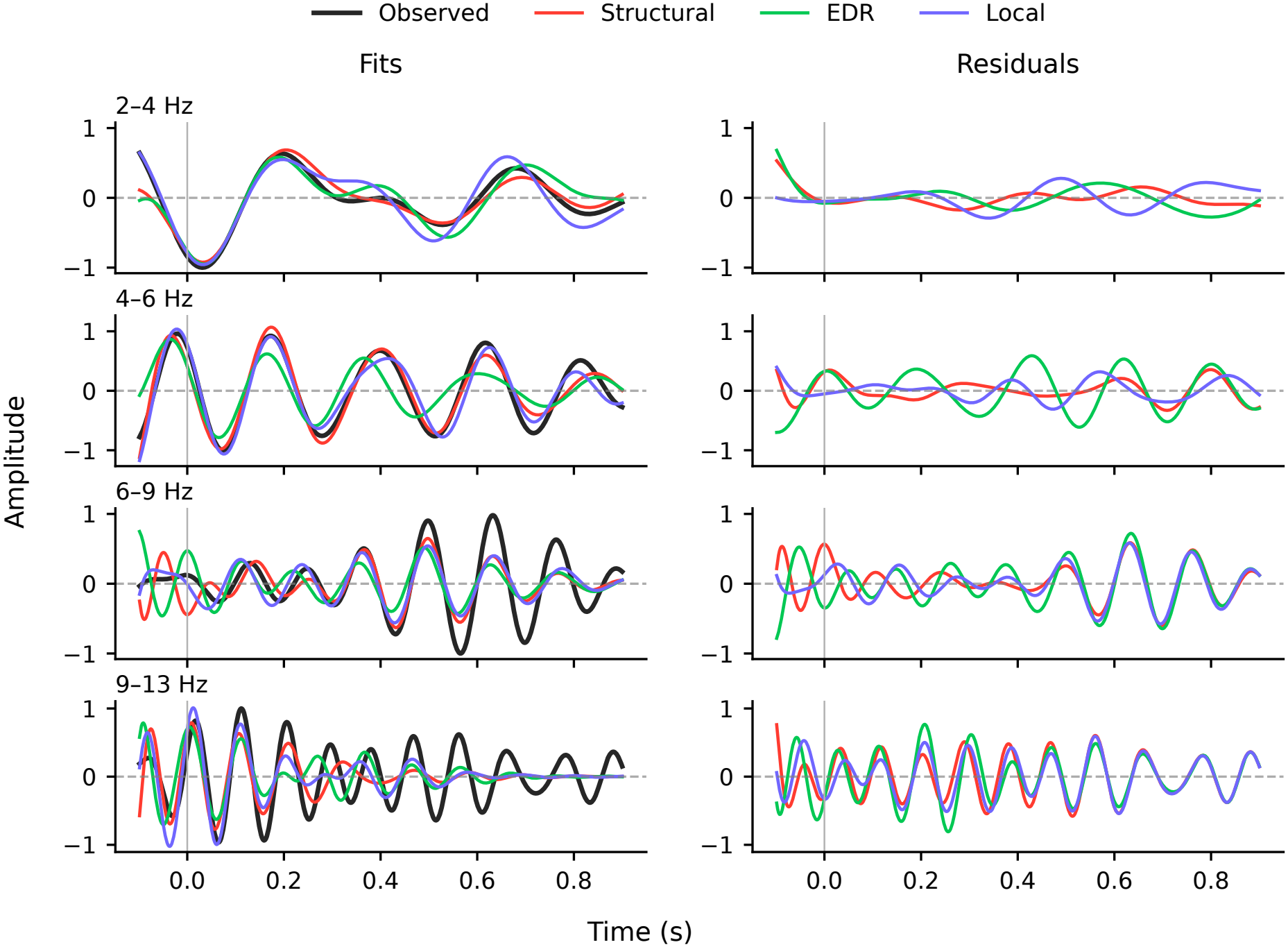
Observed and fitted parcel trajectories and residuals. The left column shows the observed parcel signal (black) and the three fitted trajectories. The right column shows the observed minus fitted signal, using the same amplitude scale. Rows show 2–4, 4–6, 6–9, and 9–13 Hz for participant 113922, left hand, using the response pooled across runs 10 and 11. Parcels are 9, 94, 25, and 71 in row order. Within each row, all signals are divided by the maximum absolute observed amplitude. Time is relative to movement onset (vertical line). The full displayed window was used for fitting, so these are in-sample reconstructions.

### Section S4. Graph-mode fits and relaxation times

The modal fits use the same 11 frequency intervals, filtering, and fitting window as the regional analysis. Figures S6–S8 show participant averages over the four separately fitted conditions and paired differences in the graph-specific modal scores (Section S2). The structural advantage in modal scores across 2–13 Hz reported in the main Results also holds for each condition separately. Above 13 Hz, scores and differences between graphs are small.

At 0.5–2 Hz and 100 parcels, the structural graph gives lower mean modal fits than either control in all four conditions. Nearly all fits reach the upper relaxation-time bound of 1 s, limiting interpretation of this comparison.

**Fig. S6.**
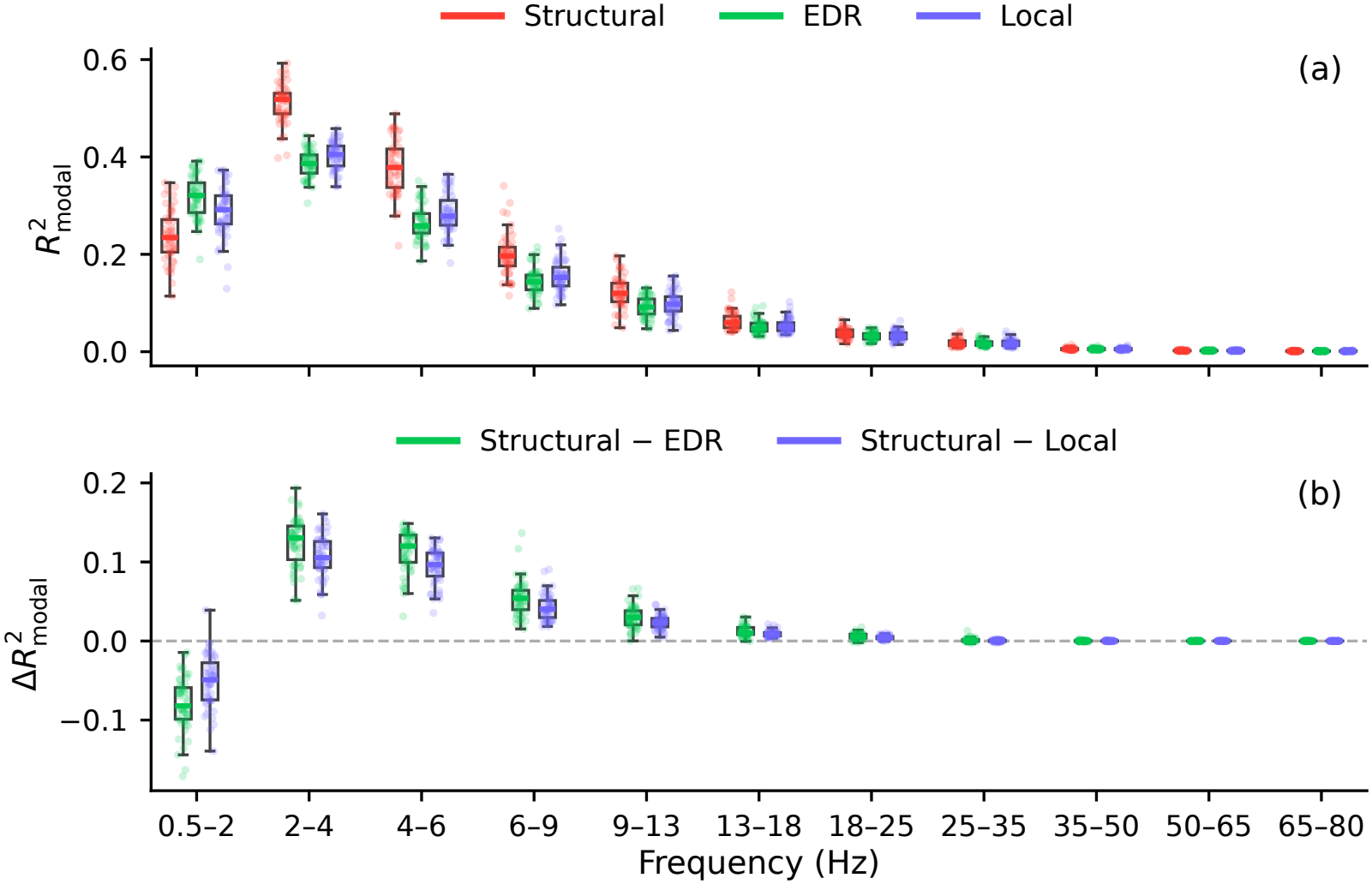
Modal fits and paired differences at 100 parcels. (a) In-sample 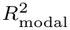 for each graph. (b) Paired differences 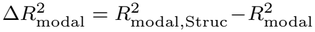. Each condition uses pooled runs 10 and 11. Points show 51 participants, averaging four condition scores within each participant (Schaefer2018, 100 parcels). Boxes show medians and interquartile ranges; whiskers reach the most extreme observations within 1.5 interquartile ranges.

**Fig. S7.**
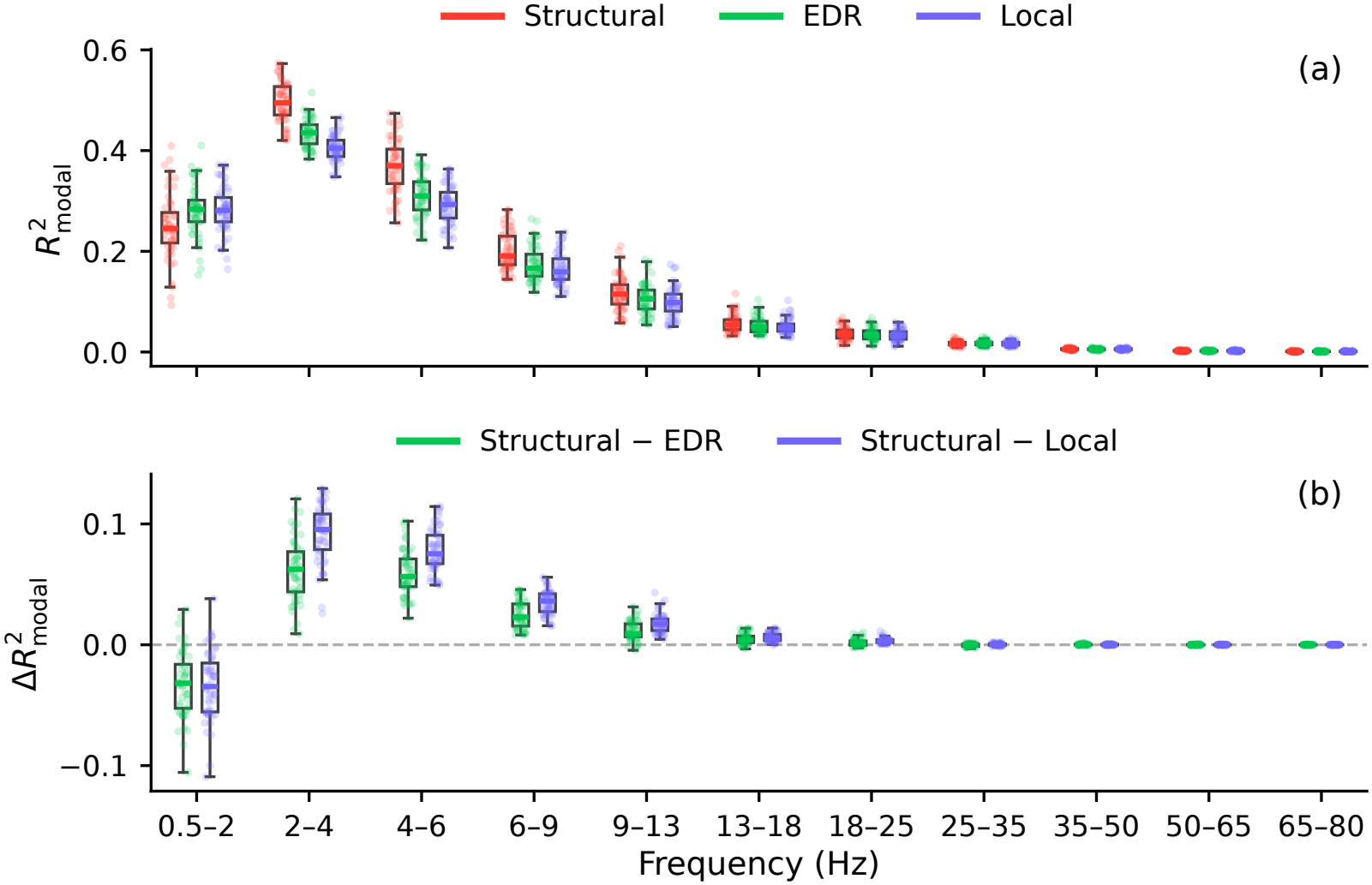
Modal fits and paired differences at 200 parcels. (a) In-sample 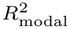 for each graph. (b) Paired differences 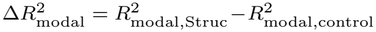. Each condition uses pooled runs 10 and 11. Points show 51 participants, averaging four condition scores within each participant (Schaefer2018, 200 parcels). Boxes show medians and interquartile ranges; whiskers reach the most extreme observations within 1.5 interquartile ranges.

**Fig. S8.**
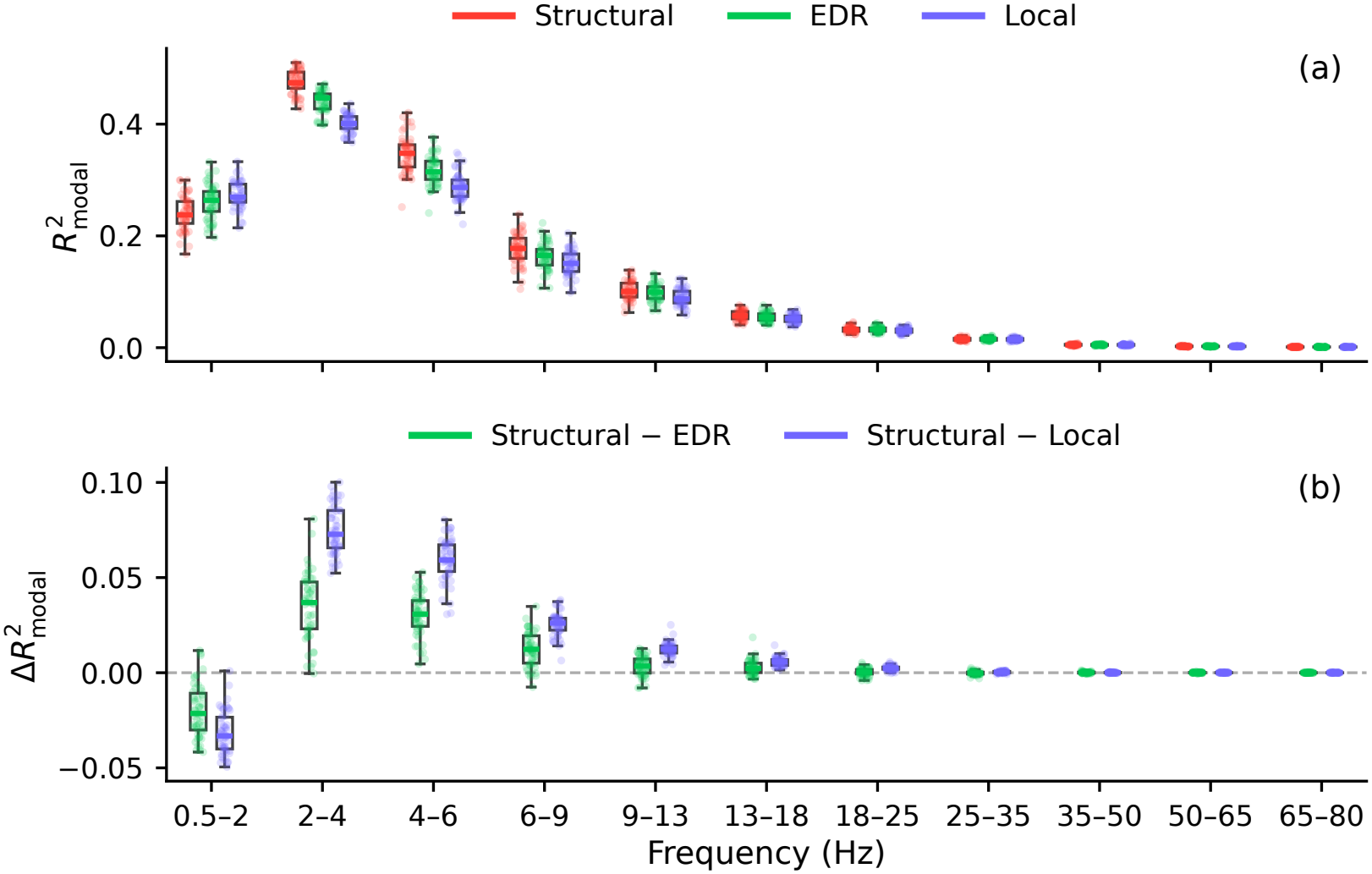
Modal fits and paired differences at 400 parcels. (a) In-sample 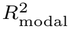 for each graph. (b) Paired differences 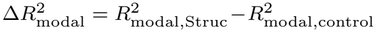. Each condition uses pooled runs 10 and 11. Points show 51 participants, averaging four condition scores within each participant (Schaefer2018, 400 parcels). Boxes show medians and interquartile ranges; whiskers reach the most extreme observations within 1.5 interquartile ranges.

#### Fitted relaxation times

Table S4, Table S5, and Table S6 report the fitted modal relaxation times *τ*^*^ for the four intervals between 2 and 13 Hz at 100, 200, and 400 parcels. No modal fit in these intervals reaches either relaxation-time bound. At higher frequencies, all modal fits between 25 and 80 Hz reach the lower bound, *τ*^*^ = 10 ms. Standard deviations use a divisor equal to the number of included participants. The fitted timescales are effective parameters that depend on preprocessing and the fitting procedure.

**Table S4.** Modal-fit relaxation times at 100 parcels. Mean (s.d.) of *τ* ^*^ in milliseconds for the four intervals between 2 and 13 Hz across 51 participants, using responses pooled across runs 10 and 11 and the Schaefer2018 100-ROI parcellation.

| Task | Band (Hz) | Structural | EDR | Local |
|---|---|---|---|---|
| Left Hand | 2–4 | 482 (104) | 473 (59) | 507 (85) |
|  | 4–6 | 181 (19) | 175 (19) | 190 (24) |
|  | 6–9 | 85 (14) | 84 (13) | 87 (14) |
|  | 9–13 | 42 (5) | 42 (6) | 45 (6) |
| Right Hand | 2–4 | 506 (108) | 479 (100) | 512 (92) |
|  | 4–6 | 178 (25) | 169 (22) | 186 (23) |
|  | 6–9 | 84 (12) | 85 (12) | 88 (12) |
|  | 9–13 | 41 (5) | 42 (6) | 45 (7) |
| Left Foot | 2–4 | 522 (107) | 484 (101) | 532 (116) |
|  | 4–6 | 183 (25) | 179 (24) | 183 (26) |
|  | 6–9 | 85 (11) | 87 (12) | 94 (13) |
|  | 9–13 | 42 (5) | 43 (6) | 45 (8) |
| Right Foot | 2–4 | 507 (109) | 493 (93) | 518 (109) |
|  | 4–6 | 176 (28) | 173 (27) | 183 (27) |
|  | 6–9 | 87 (12) | 86 (15) | 90 (12) |
|  | 9–13 | 40 (4) | 42 (5) | 42 (5) |

**Table S5.** Modal-fit relaxation times at 200 parcels. Mean (s.d.) of *τ* ^*^ in milliseconds for the four intervals between 2 and 13 Hz across 51 participants, using responses pooled across runs 10 and 11 and the Schaefer2018 200-ROI parcellation.

| Task | Band (Hz) | Structural | EDR | Local |
|---|---|---|---|---|
| Left Hand | 2–4 | 469 (106) | 500 (95) | 499 (98) |
|  | 4–6 | 176 (22) | 183 (21) | 191 (25) |
|  | 6–9 | 80 (9) | 86 (8) | 88 (11) |
|  | 9–13 | 43 (5) | 44 (5) | 45 (6) |
| Right Hand | 2–4 | 497 (94) | 499 (68) | 508 (88) |
|  | 4–6 | 179 (21) | 190 (22) | 195 (24) |
|  | 6–9 | 82 (11) | 88 (10) | 89 (11) |
|  | 9–13 | 41 (4) | 44 (5) | 46 (7) |
| Left Foot | 2–4 | 502 (111) | 532 (108) | 517 (112) |
|  | 4–6 | 178 (25) | 183 (22) | 193 (23) |
|  | 6–9 | 81 (12) | 83 (10) | 87 (12) |
|  | 9–13 | 41 (4) | 43 (5) | 45 (6) |
| Right Foot | 2–4 | 499 (105) | 511 (81) | 514 (95) |
|  | 4–6 | 173 (20) | 182 (23) | 183 (22) |
|  | 6–9 | 82 (11) | 87 (11) | 87 (10) |
|  | 9–13 | 41 (4) | 43 (5) | 44 (6) |

**Table S6.** Modal-fit relaxation times at 400 parcels. Mean (s.d.) of *τ* ^*^ in milliseconds for the four intervals between 2 and 13 Hz across 51 participants, using responses pooled across runs 10 and 11 and the Schaefer2018 400-ROI parcellation.

| Task | Band (Hz) | Structural | EDR | Local |
|---|---|---|---|---|
| Left Hand | 2–4 | 466 (56) | 477 (57) | 498 (61) |
|  | 4–6 | 165 (12) | 178 (14) | 179 (15) |
|  | 6–9 | 79 (7) | 85 (7) | 87 (7) |
|  | 9–13 | 39 (3) | 42 (4) | 42 (4) |
| Right Hand | 2–4 | 467 (59) | 478 (60) | 485 (57) |
|  | 4–6 | 166 (14) | 177 (14) | 181 (17) |
|  | 6–9 | 77 (6) | 82 (6) | 85 (9) |
|  | 9–13 | 39 (3) | 41 (3) | 41 (4) |
| Left Foot | 2–4 | 478 (69) | 475 (51) | 495 (66) |
|  | 4–6 | 169 (13) | 181 (16) | 184 (16) |
|  | 6–9 | 77 (6) | 81 (6) | 84 (7) |
|  | 9–13 | 39 (3) | 42 (3) | 42 (3) |
| Right Foot | 2–4 | 481 (63) | 491 (58) | 506 (70) |
|  | 4–6 | 169 (14) | 178 (14) | 182 (16) |
|  | 6–9 | 78 (8) | 84 (7) | 85 (10) |
|  | 9–13 | 38 (3) | 41 (3) | 42 (3) |

### Section S5. Contribution of temporal constraints

We compare the model with a fit that uses the same graph modes but allows their amplitudes to vary freely at every time point. Both fits use the same leakage-aware basis, **R**_ROI_**V**_*K*_, and the same score. This comparison uses 100 parcels, 2–4 and 4–8 Hz, and *τ* ∈ [0.01, 1] s for the dynamical fits. Fig. S9 shows how the structural advantage changes when the temporal constraints are imposed,

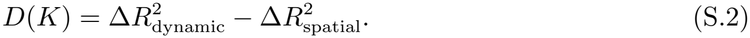

A positive value means that the temporal constraints reduce fit quality less for the structural graph than for the control. Mean *D*(99) is positive against both controls in both bands (Fig. S9).

**Fig. S9.**
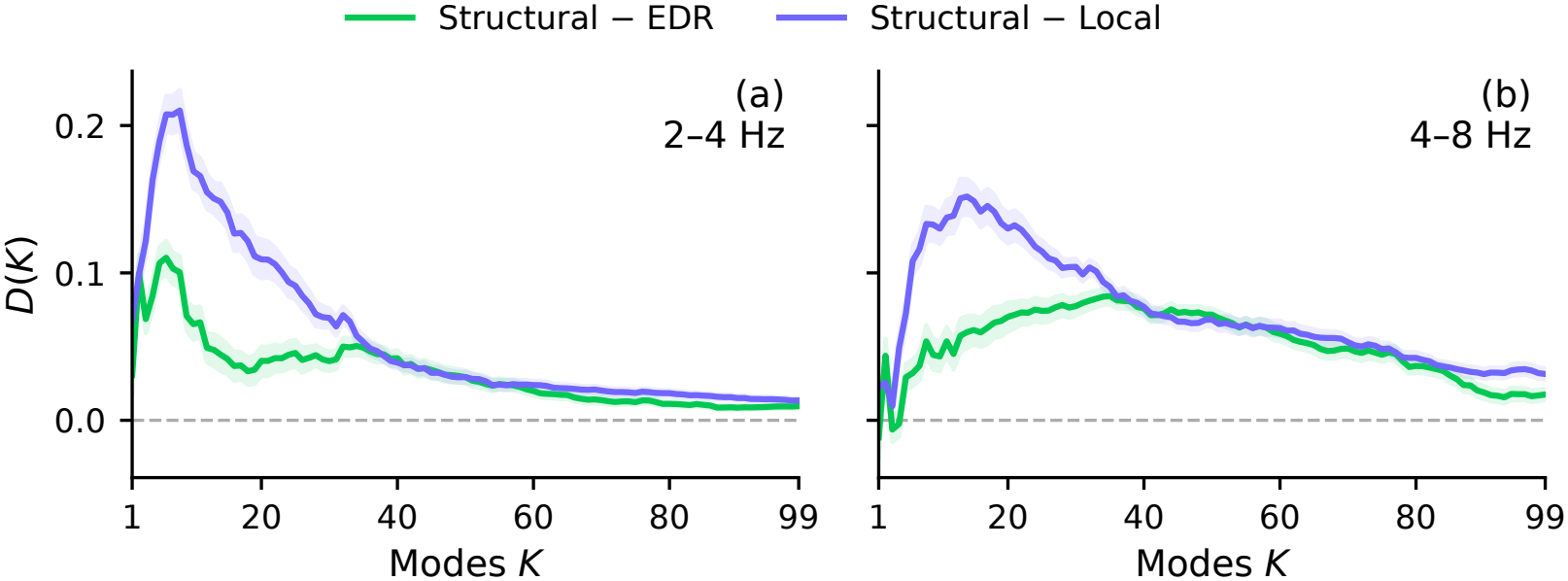
Effect of the temporal model on the structural advantage. *D*(*K*) compares the structural advantage with and without temporal constraints on the modal amplitudes. Positive values mean that these constraints reduce fit quality less for the structural graph than for the control. Panels show 2–4 and 4–8 Hz. Fits use responses pooled across runs 10 and 11. Lines show means across 51 participants after averaging the four motor conditions. Shading shows pointwise 95% participant-bootstrap intervals (Schaefer2018 100-ROI parcellation).

### Section S6. Parcel relabelling

We examine how the fit depends on the assignment of graph nodes to brain regions. Relabelling preserves the graph’s connections, weights, and eigenvalues while changing their regional assignment and the corresponding connection lengths. The recorded signals and parcel resolution matrix remain associated with their original regions.

For each graph, we generate 25 relabellings, 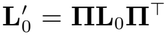, and refit the 204 responses pooled across runs 10 and 11 from 51 participants using 100 parcels, 4–8 Hz, 20 retained modes, and *τ* ∈ [0.01, 1] s. Here **Π** is a permutation matrix. We use 20 modes to examine regional assignment in a reduced-mode setting where the structural advantage is already present. The fitting window is −0.1 to 0.9 s relative to movement onset.

For each participant, we average scores across conditions and the 25 relabellings before comparing them with the original graph. We resample participants 5,000 times to estimate a 95% interval for the mean change, keeping the same set of relabelled graphs. These intervals are calculated separately for each comparison, without adjustment for multiple comparisons.

Relabelling produces a small mean decrease in structural fit, with an interval that includes zero (Fig. S10).

**Fig. S10.**
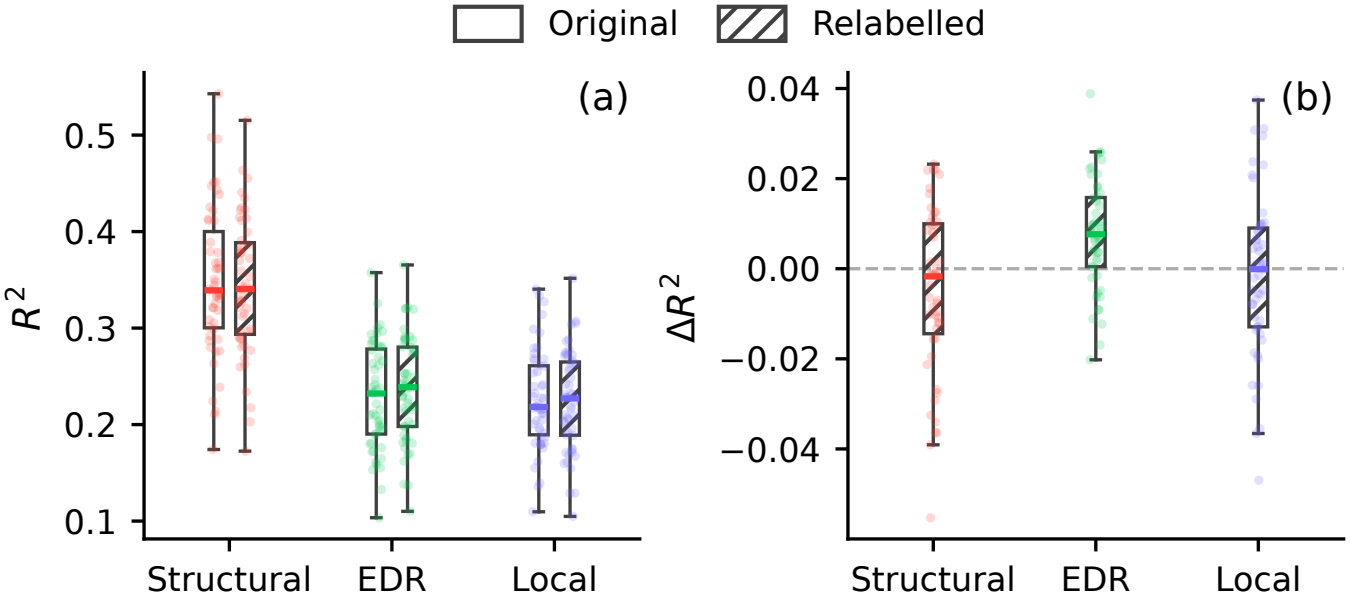
Reconstruction after parcel relabelling. (a) Parcel-space *R*^2^ for original and relabelled graphs. (b) Within-participant changes relative to each graph’s original score. Points show 51 participants, averaging four conditions and, for relabelled graphs, 25 permutations. Responses pool runs 10 and 11. Boxes show medians and interquartile ranges; whiskers reach the most extreme observations within 1.5 interquartile ranges. See Table S7 for means and pointwise 95% intervals.

### Section S7. Phase-randomized signals

We randomize the waveform of movement-locked averages while preserving spectral relationships between regions. Fits use all 51 participants, four conditions, 99 modes, and the 2–4, 4–6, 6–9, and 9–13 Hz intervals (Section S2).

For each filtered 2.4-s epoch, we generate 25 surrogates by adding the same random Fourier phase to every parcel at each frequency,

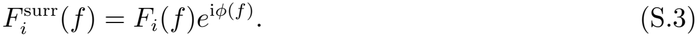

Here *F*_*i*_(*f*) is the Fourier transform of parcel *i*. We draw *ϕ*(*f*) independently and uniformly from [0, 2*π*) at positive frequencies. Conjugate symmetry keeps the signals real; zero frequency and the Nyquist component, when present, remain unchanged.

The shared phase preserves each parcel’s full-epoch auto-spectrum,

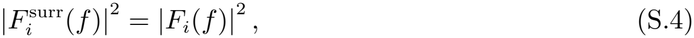

and the full-epoch cross-spectrum between any two parcels *i* and *j*,

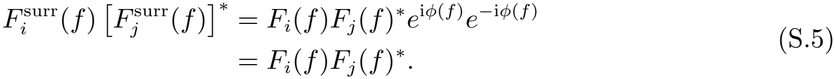

Here ^*^ denotes complex conjugation. The transformation therefore preserves each parcel’s power spectrum and the phase differences between parcels, while changing the waveform and its alignment to onset. These equalities hold for the full epoch; cropped-window spectra and amplitude distributions may change. We then crop the surrogates and refit *τ* and all coefficients, using identical signals for every graph.

We average scores across conditions within participants and compare the observed structural advantage with its mean across 25 surrogates. Pointwise 95% intervals for the group mean use 10,000 participant-bootstrap samples, with the surrogates fixed and no adjustment for multiple comparisons.

The structural graph continues to give higher mean regional scores than both controls for the phase-randomized responses, with some differences larger than in the original responses (Fig. S11). The observed-minus-surrogate difference has a pointwise 95% interval above zero only for the comparison with EDR at 9–13 Hz.

**Fig. S11.**
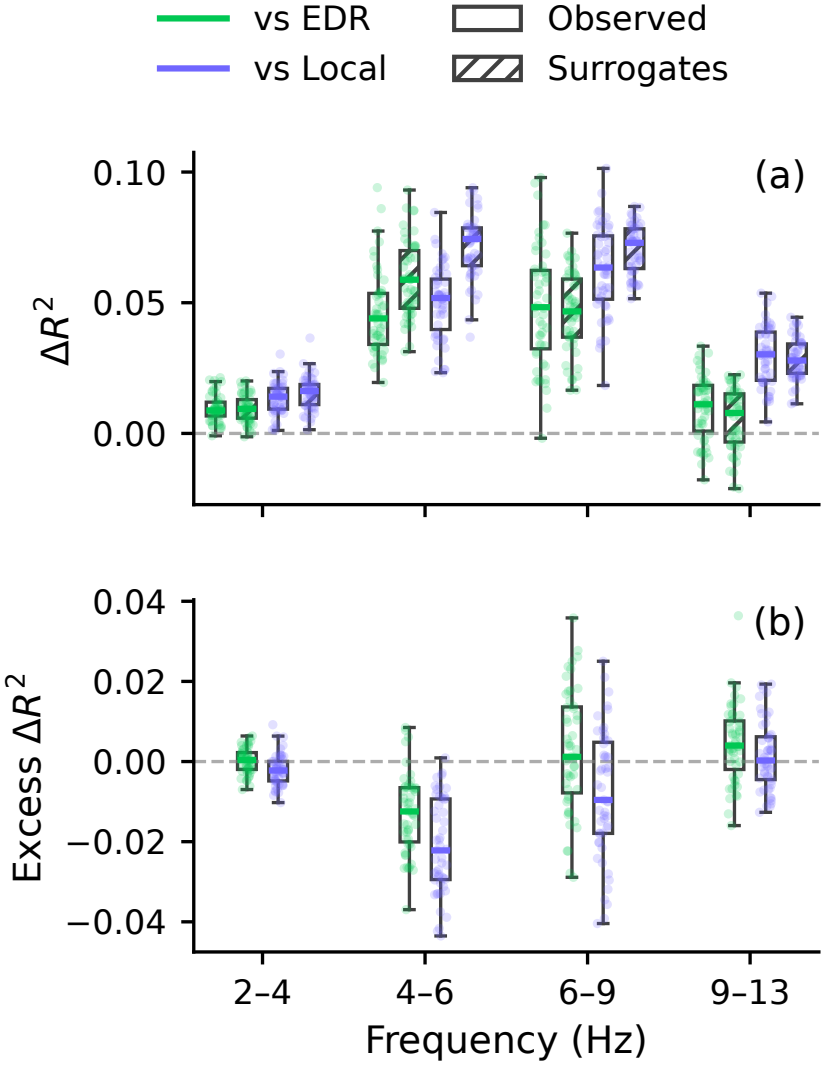
Structural advantage in observed and randomized responses. (a) Observed structural-minus-control Δ*R*^2^ (unhatched boxes) and its mean across 25 phase-randomized surrogates (hatched boxes). (b) Observed minus mean surrogate advantage. Colors identify the controls. Points show 51 participants after averaging conditions. Boxes show medians and interquartile ranges; whiskers reach the most extreme observations within 1.5 interquartile ranges. Responses pool runs 10 and 11. All fits use 99 modes, with coefficients and *τ* refitted for each response and graph. See Table S7 for means and pointwise 95% intervals.

### Section S8. Transferring the relaxation time between conditions

We test whether the relaxation time estimated in one motor condition can be used in another condition of the same participant. For each graph and band, we keep *τ* from the first condition fixed and fit the 198 linear coefficients to the second condition’s signals, using its own parcel resolution matrix. For comparison, we also fit both *τ* and the response coefficients to the second condition. Both directions of all six condition pairs are included, with each condition represented by its pooled two-run response, and scores are averaged within participants. Pointwise 95% intervals use 10,000 participant-bootstrap samples, without adjustment for multiple comparisons.

Structural fit decreases slightly when the relaxation time is taken from another condition. The structural advantage remains positive against both controls in all four frequency intervals, with pointwise intervals above zero (Fig. S12).

**Fig. S12.**
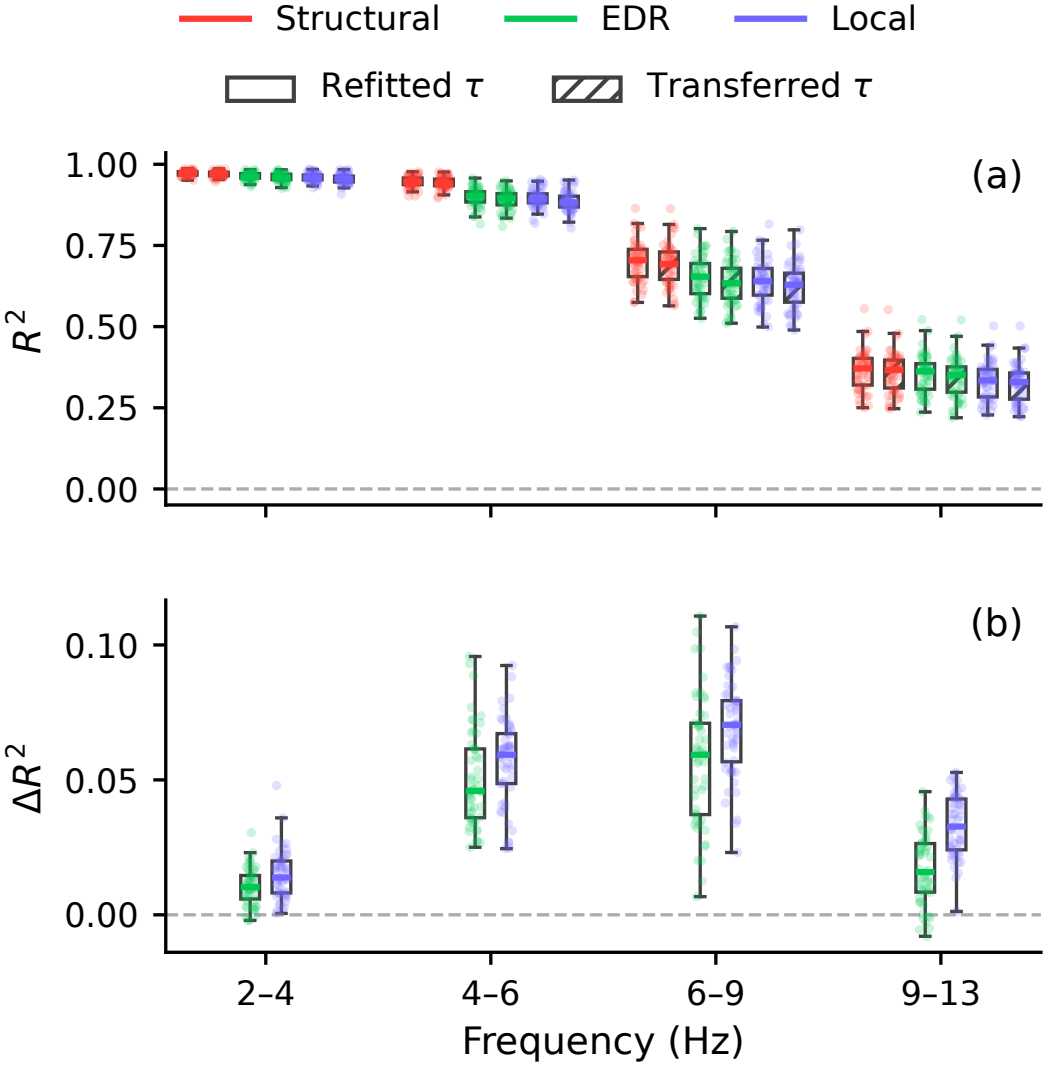
Using a timescale fitted to a different motor condition. (a) Parcel-space *R*^2^ with *τ* fitted to the current condition (unhatched) or taken from another condition (hatched). The other coefficients are fitted to the current condition in both cases. (b) Structural-minus-control advantage with transferred *τ* . Points show 51 participants, averaging all 12 ordered condition pairs. Responses pool runs 10 and 11. Boxes show medians and interquartile ranges; whiskers reach the most extreme observations within 1.5 interquartile ranges. Bands are 2–4, 4–6, 6–9, and 9–13 Hz. See Table S7 for means and pointwise 95% intervals.

**Table S7.**
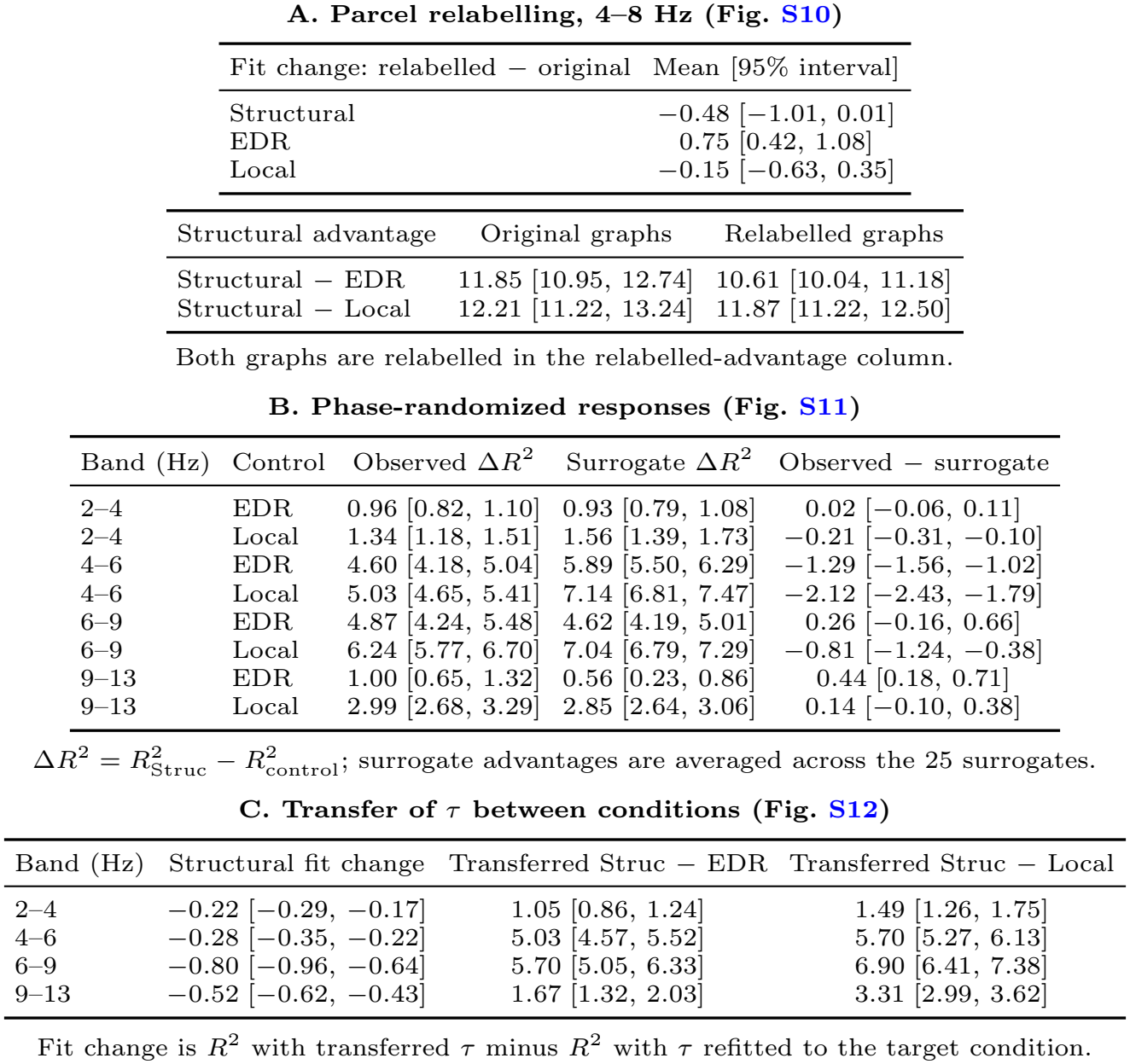
Relabelling, surrogate, and timescale-transfer statistics. Entries are means [pointwise 95% participant-bootstrap intervals], with all differences multiplied by 100 (percentage points of explained variance). All fits use 100 parcels and 51 participants, with conditions averaged within participants. Relabelling uses 20 modes and 5,000 bootstrap samples; surrogate and transfer fits use 99 modes and 10,000 samples. The 25 relabellings and 25 surrogates are held fixed during resampling. Transfer scores average all 12 ordered condition pairs, with target coefficients refitted. Intervals are not adjusted for multiple comparisons.

| **A. Parcel relabelling, 4–8 Hz (Fig. S10)** |  |  |  |  |
| Fit change: relabelled − original | Mean [95% interval] |  |  |  |
|---|---|---|---|---|
| Structural | −0.48 [−1.01, 0.01] |  |  |  |
| EDR | 0.75 [0.42, 1.08] |  |  |  |
| Local | −0.15 [−0.63, 0.35] |  |  |  |
| Structural advantage | Original graphs | Relabelled graphs |  |  |
| Structural − EDR | 11.85 [10.95, 12.74] | 10.61 [10.04, 11.18] |  |  |
| Structural − Local | 12.21 [11.22, 13.24] | 11.87 [11.22, 12.50] |  |  |
| **B. Phase-randomized responses (Fig. S11)** |  |  |  |  |
| Band (Hz) | Control | Observed Δ*R*<sup>2</sup> | Surrogate Δ*R*<sup>2</sup> | Observed − surrogate |
| 2–4 | EDR | 0.96 [0.82, 1.10] | 0.93 [0.79, 1.08] | 0.02 [−0.06, 0.11] |
| 2–4 | Local | 1.34 [1.18, 1.51] | 1.56 [1.39, 1.73] | −0.21 [−0.31, −0.10] |
| 4–6 | EDR | 4.60 [4.18, 5.04] | 5.89 [5.50, 6.29] | −1.29 [−1.56, −1.02] |
| 4–6 | Local | 5.03 [4.65, 5.41] | 7.14 [6.81, 7.47] | −2.12 [−2.43, −1.79] |
| 6–9 | EDR | 4.87 [4.24, 5.48] | 4.62 [4.19, 5.01] | 0.26 [−0.16, 0.66] |
| 6–9 | Local | 6.24 [5.77, 6.70] | 7.04 [6.79, 7.29] | −0.81 [−1.24, −0.38] |
| 9–13 | EDR | 1.00 [0.65, 1.32] | 0.56 [0.23, 0.86] | 0.44 [0.18, 0.71] |
| 9–13 | Local | 2.99 [2.68, 3.29] | 2.85 [2.64, 3.06] | 0.14 [−0.10, 0.38] |
| **C. Transfer of** *τ* **between conditions (Fig. S12)** |  |  |  |  |
| Band (Hz) | Structural fit change | Transferred Struc − EDR | Transferred Struc − Local |  |
| 2–4 | −0.22 [−0.29, −0.17] | 1.05 [0.86, 1.24] | 1.49 [1.26, 1.75] |  |
| 4–6 | −0.28 [−0.35, −0.22] | 5.03 [4.57, 5.52] | 5.70 [5.27, 6.13] |  |
| 6–9 | −0.80 [−0.96, −0.64] | 5.70 [5.05, 6.33] | 6.90 [6.41, 7.38] |  |
| 9–13 | −0.52 [−0.62, −0.43] | 1.67 [1.32, 2.03] | 3.31 [2.99, 3.62] |  |

Both graphs are relabelled in the relabelled-advantage column.
Δ*R*<sup>2</sup> = *R*<sup>2</sup><sub>Struc</sub> − *R*<sup>2</sup><sub>control</sub>; surrogate advantages are averaged across the 25 surrogates.
Fit change is *R*<sup>2</sup> with transferred *τ* minus *R*<sup>2</sup> with *τ* refitted to the target condition.

### Section S9. Filter and fitting-window sensitivity

We test whether the structural advantage persists when we change the filter or the time window used for fitting. The analysis uses the same 51 participants, responses pooled across runs 10 and 11, and four frequency intervals as the preceding validation analyses. We vary one choice at a time around the original fourth-order filter and −0.1 to 0.9 s window. Filter orders are 2, 4, and 6. Window durations are 0.8, 1.0, and 1.2 s with the start fixed at −0.1 s. Separately, window starts are −0.1, 0, and 0.1 s with duration fixed at 1 s.

Filtering is applied to the full parcel epoch before cropping. Source reconstruction, parcellation, graph operators, and leakage mapping remain fixed. We fit every graph again using all 99 retained modes and the same relaxation-time bounds as the primary analysis. The reference setting reproduces the main frequency comparison. We average scores across conditions within each participant, then subtract each control score from the structural score. Pointwise 95% intervals use 10,000 participant-bootstrap samples, without adjustment for multiple comparisons.

The structural graph has a positive mean advantage over both controls under every tested setting (Fig. S13), with all pointwise 95% intervals above zero. The smallest lower endpoint is 0.29 percentage points (Structural − EDR, 9–13 Hz, 0.1-s window start). No fitted timescale reaches either bound.

**Fig. S13.**
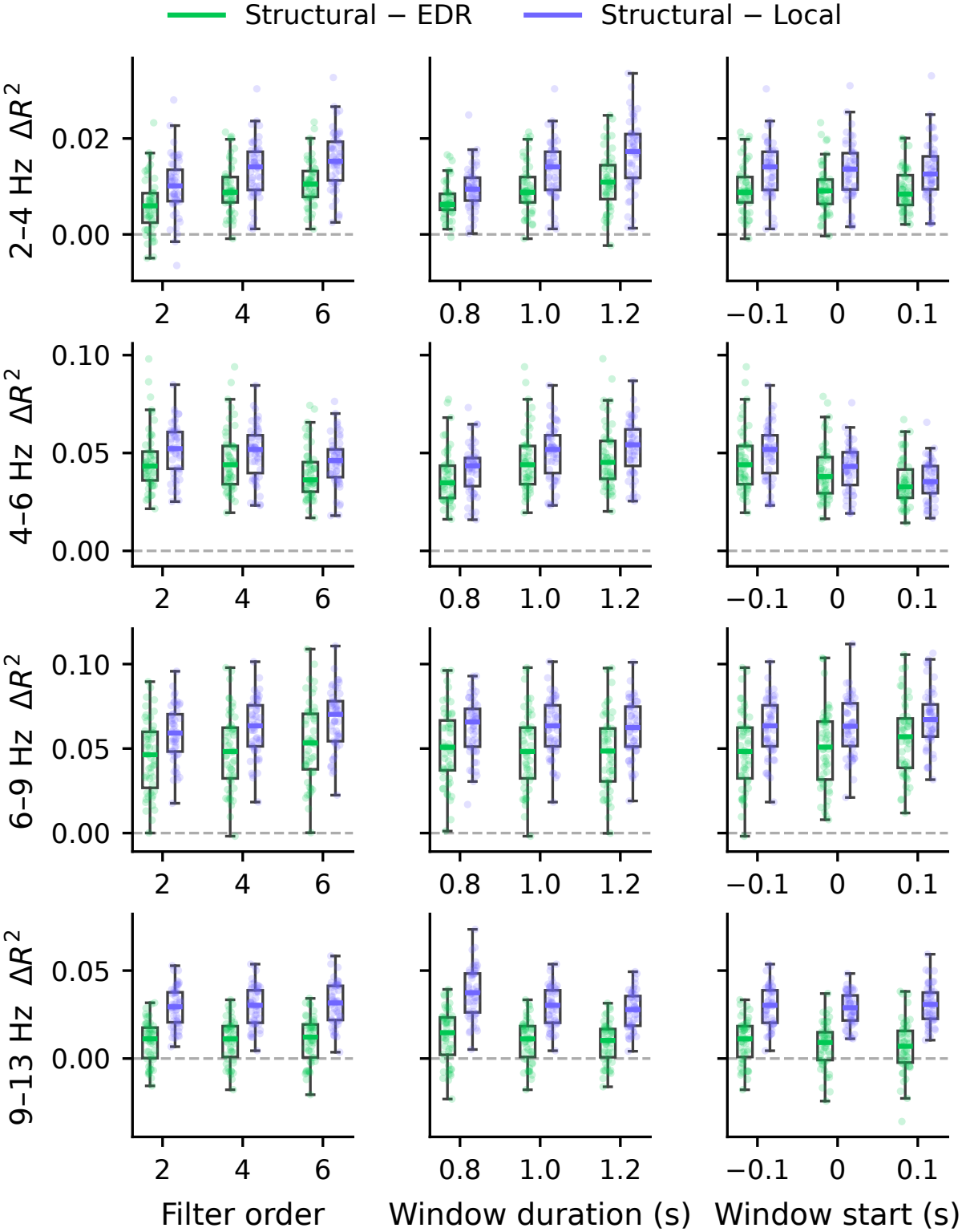
Structural reconstruction advantage across filter and window settings. Rows show the four frequency intervals. Columns vary filter order, window duration with the start fixed at −0.1 s, and window start with duration fixed at 1 s. Times are relative to movement onset. The reference setting is repeated across columns. Points show paired structural-minus-control *R*^2^ for 51 participants after averaging conditions. Boxes show medians and interquartile ranges; whiskers reach the most extreme observations within 1.5 interquartile ranges. Positive values favour the structural graph. Responses pool runs 10 and 11; all coefficients and *τ* are refitted for each graph and setting. Pointwise intervals for the mean advantages are summarized in the text.

